# Variant Perturb-Seq classifies developmental variants by mechanism of action

**DOI:** 10.64898/2026.12.02.770927

**Authors:** Anjana Sundarrajan, Sushama Sivakumar, Chikara Takeuchi, Huan Zhao, Minnie Deng, Mpathi Nzima, David C. Park, Lei Wang, Lydia Flores, Sean C. Goetsch, Shubham Vashishtha, Yihan Wang, Rongqing Yuan, Qian Cong, Benjamin R. Sabari, Rhett A. Kovall, Nikhil V. Munshi, Gary C. Hon

## Abstract

Rare patient variants often expose unrecognized protein functions, yet for most disease-associated missense variants their mechanism of action remains unknown. Methods that characterize variants at scale sacrifice genomic context, phenotypic resolution, or developmental relevance. Here we describe Variant Perturb-Seq, which couples optimized prime editing in human pluripotent stem cells with single-cell transcriptomics to test variants at their endogenous loci and define transcriptome-wide phenotypes in stem-cell models of human development. Surveying ClinVar variants across cardiac transcription factors, we find that most variants produce regulator-specific transcriptional phenotypes. For TBX5, which is mutated in Holt-Oram syndrome, pathogenic variants convergently disrupt cardiac differentiation gene programs, and this transcriptional signature accurately classifies the pathogenicity of patient variants. Saturation mutagenesis across a single exon of TBX5 identifies two hotspots of linearly clustered, mutation-sensitive residues that are depleted of variation in healthy populations, contain ClinVar variants, and form a contiguous surface. Two variants on this surface, L135R and H164Q, have distinct molecular and cellular consequences, and L135R disrupts TBX5-GATA4 binding, identifying the surface as a hub for co-factor interaction. Thus, Variant Perturb-Seq provides a generalizable platform for variant-to-function mapping in developmental disease.

**Highlights:**

- Variant Perturb-Seq scalably maps variants to expression phenotypes in development.
- ClinVar variants of transcription factors cause distinct regulatory network rewiring.
- Saturation mutagenesis reveals a structural surface for TBX5 co-factor interaction.
- TBX5 L135R and H164Q patient variants distinctly impact lineage commitment.
- Variant Perturb-Seq enables classification of disease mutations by mechanism of action.

## Introduction

Rare patient variants represent a natural experiment for uncovering the mechanistic underpinnings of fundamental biological processes. For example, LDLR mutations cause familial hypercholesterolemia (FH), but specific missense mutations revealed new cell biological pathways^1^. Analysis of the LDLR J.D. (Y807C) variant, which maps to the cytoplasmic tail, led to the mechanistic dissection of a consensus sorting sequence (NPXY) required for receptor internalization^2,3^. Similarly, analysis of specific proline mutations in neurofilament proteins that cause Charcot-Marie-Tooth (CMT) disease demonstrated that low-complexity domain (LCD) interactions were required to establish a dynamic assembly equilibrium^4^. Collectively, these examples highlight how human disease mutations have led investigators to discover novel biochemical mechanisms. In this regard, an ever expanding number of pathogenic/likely pathogenic (P/LP) human variants exist in ClinVar, all of which carry untapped potential for identifying new protein domains and illuminating new biology.

Although human genetics pinpoints key genes required for disease pathogenesis, the mechanism of action (MOA) for a given variant may not be immediately obvious. When a new disease-associated mutation is proposed as a causal variant, it is typically assumed to be a loss-of-function (LOF) allele. However, missense variants can function by LOF, gain-of-function (GOF), or dominant negative (DN) mechanisms^5^. Thus, each variant must be carefully studied in the appropriate context for proper MOA classification. This process has clear implications for genotype-phenotype correlations, which directly impact patient prognosis. Furthermore, MOA distinctions directly influence therapeutic efficacy. For example, SCN2A alleles with opposing MOAs respond differently to sodium-channel blockers that control seizure activity^6,7^. Thus, a key objective in human disease genetics remains variant classification by MOA.

Approaches to experimentally characterize variants at scale often lack at least one key feature: genomic context, high-content and generalizable phenotypic readouts, and applicability to disease-relevant models of human development. Saturation prime editing and sensor-coupled approaches have functionally classified disease variants for NPC1, BRCA2, and TP53^8–12^. However, the phenotypes examined have been limited to unidimensional readouts based on proliferation or selection. At the single-cell level, base editing screens in human hematopoietic cells have mapped variant effects on transcriptional phenotypes^13,14^. However, current base editors are limited to specific nucleotide conversions and may introduce unintended bystander edits within the editing window, leaving many coding variants inaccessible^15^. While prime editing has been combined with single cell RNA sequencing, applications in developmental models are limited by low editing efficiency^16,17^. Here, we describe Variant Perturb-Seq, a scalable method that endogenously tests variants to define transcriptome-wide phenotypes in stem cell based models of human development. Using an optimized prime editing system achieving 70-80% efficiency in human pluripotent stem cells (hPSCs), we apply Variant Perturb-Seq to survey ClinVar variants across cardiac transcription factor (TFs) and find that most variants have regulator-specific transcriptional phenotypes.

Mutations in TBX5, a key regulator of cardiomyocyte differentiation, cause Holt-Oram Syndrome (HOS) with associated congenital heart defects (CHDs). As TBX5 is dosage sensitive, some HOS patients harbor truncation variants for one allele, resulting in haploinsufficiency. But most ClinVar variants for TBX5 are missense variants^18^. A handful of well-characterized missense variants have roles in mediating TBX5 interactions with other transcription factors including NKX2-5 and GATA4^19^. However, ∼78% of TBX5 missense variants have uncertain significance (VUSs) with no known mechanism of action. By broadly surveying ClinVar variants across TBX5, we find that pathogenic variants convergently disrupt cardiac differentiation gene programs and that this transcriptional signature can accurately classify the pathogenicity of TBX5 patient variants. Next, we perform saturation mutagenesis experiments to prospectively identify variants impacting TBX5 function, revealing two hotspots of linearly clustered variants that are functionally sensitive to mutation, depleted of sequence variation in healthy human populations, and found in ClinVar. These two hotspots form a contiguous surface on the TBX5 structure. Functional analysis of two patient variants L135R and H164Q in the TBX5 hotspot reveal that they have distinct molecular and cellular functions. Finally, we show that L135R disrupts TBX5-GATA4 interactions, indicating that the structural surface is a co-factor interaction surface. Thus, Variant Perturb-Seq is a generalizable platform for variant-to-function mapping in developmental disease.

## Results

### Variant Perturb-Seq maps sequence variants to transcriptional phenotypes in a stem cell model of development

We optimized prime editing^9,20^ in hPSCs to attain high editing efficiency (70-80% for single nucleotide edits). Tested parameters included: prime editors (PE2 vs PE7)^20,21^, incorporation of mismatch repair effectors^22^, pegRNA architectures^20^, and pegRNA design methods^23,24^ (**Figure 1a-b, S1a**). Importantly, we demonstrated the generality of the optimized system across 70 unique pegRNAs (**Figure 1c**).

**Figure 1:**
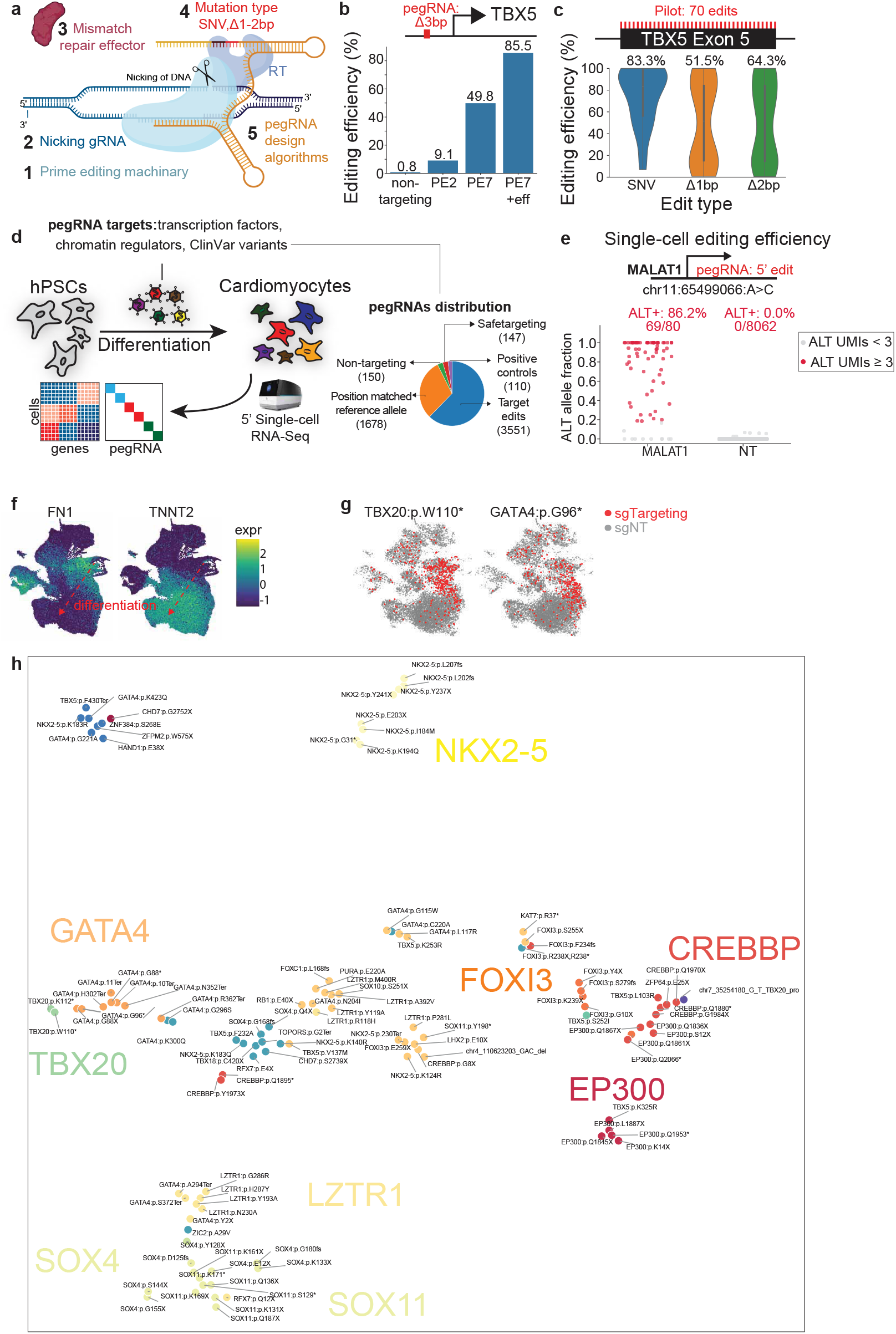
Variant Perturb-Seq maps sequence variants to transcriptional phenotypes in a stem cell model of development. a) Schematic of prime editing optimizations to achieve high editing efficiency in stem cells. b) Prime editing efficiency for a 3-bp deletion at the TBX5 promoter. Abbreviations: PE2, Prime editing 2 system ^20^; PE7, Prime editing 7 system^21^; eff -small binder effector ^22^ c) Editing efficiency across 70 edits in the TBX5 locus across 3 edit types. d) Schematic of Variant-Perturb seq in stem cell derived cardiomyocytes with distribution of pegRNAs in the study. e) Single cell editing efficiency control at the highly expressed MALAT1 gene. f) UMAP of FN1 and TNNT2 expression, and the axis of cardiac differentiation. g) UMAP of cells with pegRNAs for TBX20:p.W110* or GATA4:p.G96* shown in red. Control cells with non-targeting pegRNAs shown in grey. h) UMAP of variant phenotypes as measured by energy distance. Only variant hits are shown. Variants are colored by clusters. Gene labels are colored according to the cluster containing the majority of their corresponding variants.

Variant Perturb-Seq consists of installing pegRNAs by lentiviral transduction, followed by single-cell RNA-Seq. To test the generality of Variant Perturb-Seq to map sequence variants to transcriptional phenotypes, we performed a pilot study in H9-PE7 human pluripotent stem cells (hPSCs) by pooled screening of 5526 pegRNAs targeting 888 edits across 62 genes and 58 non coding regions **(Figure 1d, S1i).** The library included four pegRNAs per edit and two matched control pegRNAs designed to preserve the reference allele at the corresponding genomic position. In addition, olfactory gene-targeting and non-targeting pegRNAs were included as negative controls **(Figure 1d, Supplementary Table 3,4)**.

After differentiation to CMs, we performed single-cell RNA-Seq to recover 1.17M raw cells with transcriptome and pegRNA readouts. After stringent quality controls, we recovered an average of 390 cells per variant tested **(Figure S1b-f**). To assess single-cell editing efficiency, we designed control pegRNAs introducing single-nucleotide variants (SNVs) at the 5′ end of the highly expressed non-coding RNA MALAT1. We found that 75-86% of guide-positive cells were edited, with many exhibiting an alternate allele fraction of 100% **(Figure 1e, S1g**) (**Methods**). Consistent with our CRISPRi studies, truncating variants in TBX20 and GATA4 induced strong, variant specific transcriptome-wide phenotypes, marked by significantly delayed cardiomyocyte cell fate commitment, while safe-targeting controls (MALAT1 and olfactory gene pegRNAs) showed no effect^25–28^ (**Figure 1f-g, S1h).**

In this study, a subset of edits installed ClinVar variants generating deleterious truncations of cardiac transcriptional regulators. We quantified transcriptome-wide changes using energy distance relative to control perturbations (**Figure S1j**) (**Methods, Supplementary Table 5**), with each hit supported by at least two pegRNAs and the majority supported by all four designed pegRNAs (**Figure S1k**). Expectedly, we observed that deleterious truncation variants generally clustered by the gene edited, supporting the robustness of Variant Perturb-Seq readouts. Notably, we also observed functional co-clustering of variants for the transcriptional co-activators p300 and CBP, which share overlapping functions ^29–31^. In addition, truncation variants of SOX4 and SOX11 also show strong transcriptional similarity, supporting their functional cooperation^32^ **(Figure 1h)**.

Besides protein truncations, Variant Perturb-Seq also identified a diverse set of missense variants with strong transcriptional phenotypes. NKX2-5 I184M was discovered in a patient with CHD and this variant clusters transcriptionally with NKX2-5 truncations, consistent with its function to reduce DNA binding^33^ **(Figure 1h).** Similarly, GATA4 truncations transcriptionally co-cluster with the CHD variant GATA4 G296S, which acts to disrupt binding with TBX5^34^**(Figure 1h)**. Interestingly, we find that GATA4 K300Q, which may impact methylation status^35^, also co-clusters with GATA4 truncations, suggesting that this variant may act by disrupting its function **(Figure 1h).** Finally, we found 4 missense variants of LZTR1 that co-cluster: H287Y variant found in a patient with Noonan syndrome^36^, G286R documented in ClinVar from a patient with cardiovascular phenotype, and variants Y193A/N230A in the Kelch domain that likely disrupt its function in cell signaling^37,38^ **(Figure 1h).**

Together, these results indicate that Variant Perturb-Seq is a general purpose platform to map diverse types of genetic variants to transcriptional phenotypes in stem cell models of human development.

### Transcriptional phenotypes classify the pathogenicity of TBX5 patient variants

Since Variant Perturb-Seq captures the transcriptional impacts of ClinVar variants, we next asked whether this readout can classify variants by pathogenicity. We focused on TBX5, a transcription factor essential for cardiac development, with known pathogenic CHD variants as well as VUSs that highlight the need for functional approaches to resolve their clinical significance. We performed Variant Perturb-Seq targeting 100 ClinVar variants of TBX5 (∼70% pathogenic/likely pathogenic status and 30% VUS status) alongside positive controls, position-matched reference allele and negative controls **(Figure 2a, s2a, Supplementary Table 6)**. After stringent quality controls, we recovered ∼89k cells representing differentiated cardiomyocytes, with on average 333 cells per variant tested (**Figure S2b-e, S2g)**. MALAT1 control pegRNAs indicated high editing efficiency (68%) **(Figure S2f, Methods)** and stop codon controls for TBX20 and TBX5 indicated strong transcriptional phenotypes of delayed differentiation **(Figure 2b,c)**.

**Figure 2:**
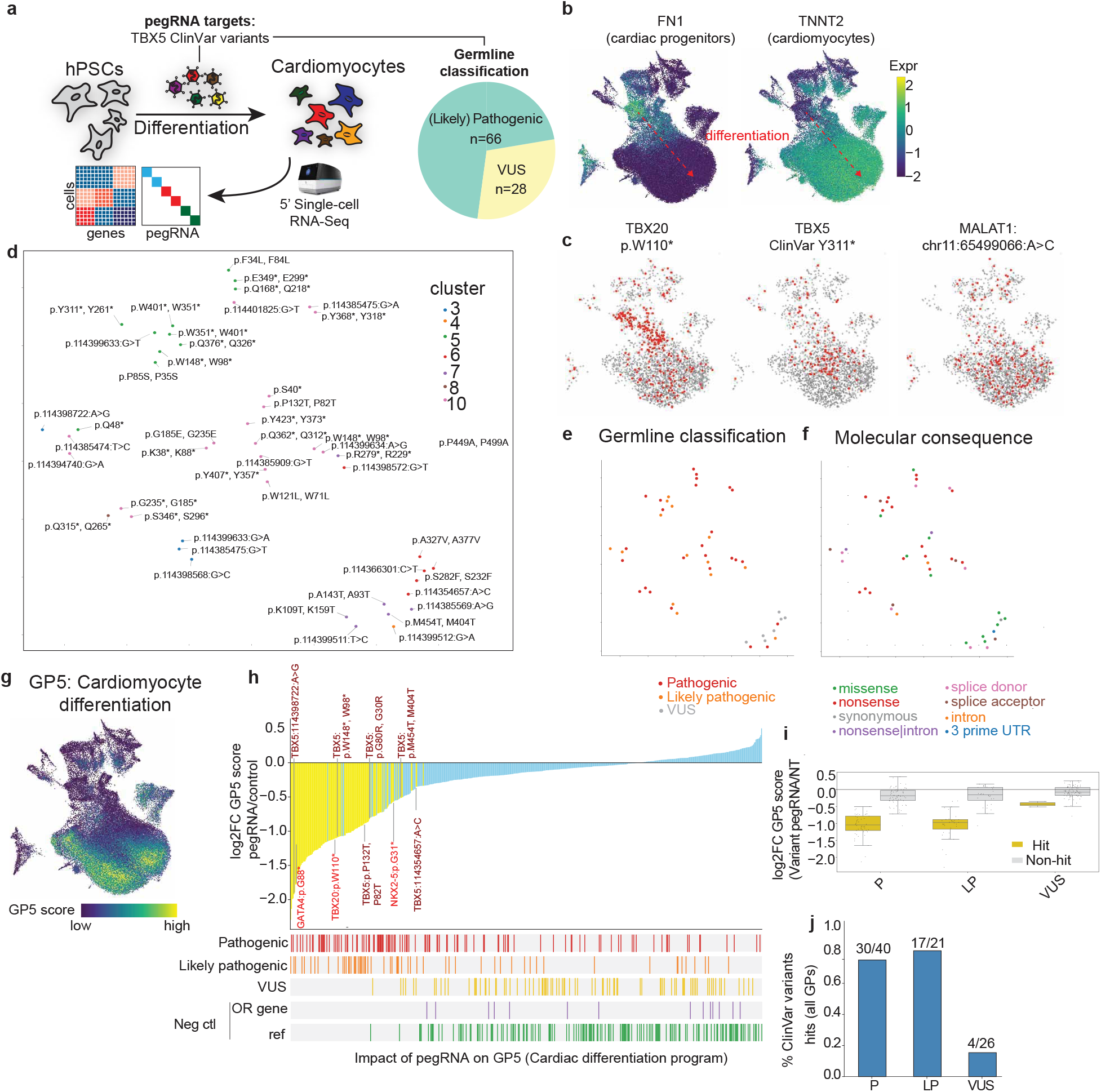
Transcriptional phenotypes classify the pathogenicity of TBX5 patient variants. a) Schematic of Variant Perturb-Seq experiment targeting TBX5 ClinVar variants. b) Cell UMAP of FN1 and TNNT2 expression to show axis of cardiac differentiation. c) UMAP of cells with pegRNAs targeting TBX20:p.W110* (early truncation control), TBX5:p.Y311* (ClinVar variant), and MALAT1 (negative control) shown in red. Control cells with non-targeting pegRNAs shown in grey. d) UMAP of variant phenotypes as measured by energy distance. Only variant hits are shown. Variants are colored by clusters. e) Feature plots with variants colored by germline classification. f) Feature plots with variants colored by molecular consequence. g) Cell UMAP illustrating gene program 5 (cardiomyocyte differentiation). h) Waterfall plot of variants ranked by their effect on GP5. Below: variants are indicated by germline classification or control status. i) Comparison of GP5 effect size between hits and non-hits across ClinVar germline classifications. Hits classified as VUSs exhibit smaller effect size than pathogenic and likely pathogenic hits. j) Total number of ClinVar variants identified as hits by GP analysis, stratified by ClinVar germline classification.

Through unbiased transcriptome-wide energy distance analysis (**Figures 2d**) (**Methods, supplementary Table 7**), we identified distinct transcriptional clusters for pathogenic variants and VUSs with each hit supported by at least three pegRNAs and the majority supported by all four **(Figures 2e, S2h)**. Notably, the majority of VUSs are missense variants, which are expected to induce more subtle transcriptional phenotypes compared to deleterious truncation mutations (**Figure 2e-f, S2i**). TBX5 exon 5, encoding part of the DNA binding domain, had the highest concentration of variants associated with transcriptome-wide changes (**Figure S2j**).

To resolve variant-associated transcriptional changes at a gene program level, we applied consensus non-negative matrix factorization (cNMF)^39^ (**Figure S2k-n, Supplementary Table 8**). Consistent with our previous CRISPRi studies of TBX5, we find that ClinVar pathogenic and likely pathogenic variants negatively impact cardiac differentiation gene programs, suggesting that many of these variants act by loss-of-function **(Figure 2g,h)**. Importantly, the vast majority of tested VUSs, matched reference-allele controls, and negative controls targeting olfactory genes have no effect on cardiac differentiation gene programs. We identified 4 VUSs that have significant negative impacts **(Figure 2i,j)**. Expectedly, the effect sizes of VUS hits are less than pathogenic truncation variants, but more than non-hit VUSs **(Figure 2i,j)**. Overall, our results indicate that transcriptional phenotypes can classify variant pathogenicity.

### Saturation mutagenesis reveals a TBX5 hotspot sensitive to genetic perturbation

Exon 5 of TBX5, which encodes a portion of the DNA-binding domain, contains the highest proportion of ClinVar variants impacting cardiomyocyte differentiation from our screen. Among exons encoding the DNA binding domain, exon 5 also harbors the most CHD-associated single nucleotide variants in ClinVar. To prospectively characterize the functional consequences of nucleotide mutations in this exon during cardiomyocyte differentiation, we performed a saturation prime editing screen **(Figure 3a)**. We designed a comprehensive library with ∼2,200 pegRNAs targeting 592 distinct variants across the 148 bp region of TBX5 exon 5, aiming to introduce all 4 nucleotide substitutions at each position, as well as single nucleotide deletions and negative controls **(Supplementary Table 9)**. To economically measure how variants impact cardiomyocyte differentiation, we coupled edited cells to a unidimensional expression readout by RNA FlowFISH^40^. We extensively optimized this approach using FN1 (early) and TBX5 (late) as sensitive, quantitative, and opposing markers of cell fate commitment during cardiomyocyte differentiation **(Figure 3b, S3a-b)**.

**Figure 3:**
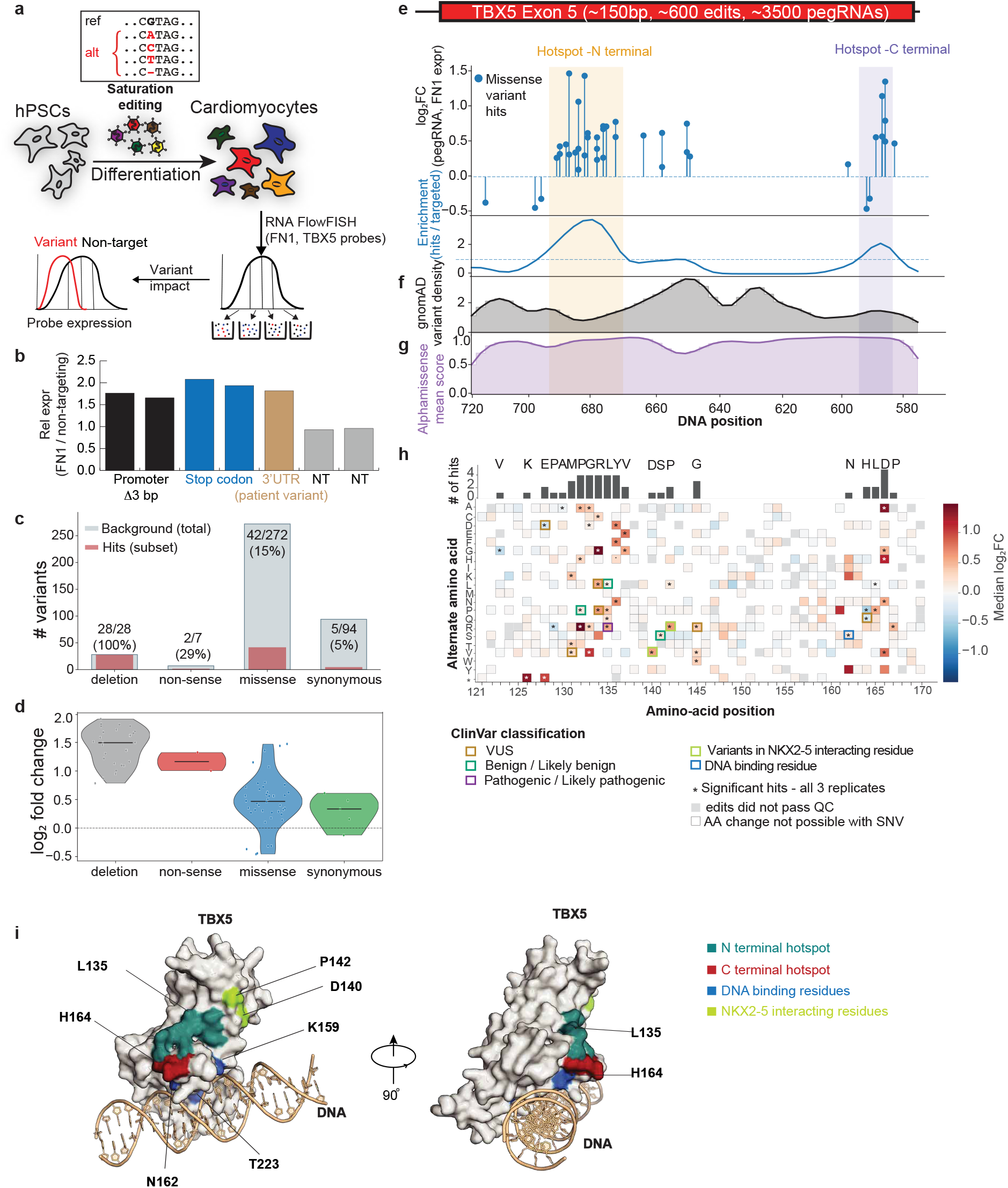
Saturation mutagenesis reveals a TBX5 hotspot sensitive to genetic perturbation. a) Schematic of a prime editing saturation mutagenesis experiment targeting TBX5 exon 5 in stem cell derived cardiomyocytes with FlowFISH readout. b) Pilot experiment demonstrating feasibility of prime editing FlowFISH for TBX5 variants. c) The number of hits recovered across mutation types in the exon 5 saturation mutagenesis experiment. d) Comparison of FN1 effect sizes across mutation types. e) Shown is TBX5 exon 5 in reverse genome coordinates (left to right: 5’ to 3’ RNA orientation). Top: FN1 effect size for missense variant hits. Bottom: Enrichment of hits over the background of targeted variants. f) Shown is the gnomad density of variants in population cohorts across TBX5 exon 5. g) Shown are Alphamissense pathogenicity scores across TBX5 exon 5. h) Variant hits in amino acid space. The X axis denotes amino acid coordinates in TBX5 exon 5. The Y axis contains all possible amino acid mutations. Asterisks (*) indicate significant hits, empty spaces are AA changes not possible with single nucleotide edits, grey boxes indicate edits not passing quality control, ClinVar variants are highlighted by colored boxes according to their Germline Pathogenicity. i) Structure of TBX5 on DNA with hotspots highlighted in 2 colors. Some of the hotspot variants like L135R and H164Q are indicated. Known residues of DNA binding including T223, N162 and K159 are shown in blue. NKX2-5 interaction residues (D140 and P142) are highlighted in fluorescent yellow.

Statistical analysis of the screen identified 77 high-confidence variants across 53 positions of exon 5 that significantly altered FN1 expression **(Figure 3c-d, S3c-d, S3f, Supplementary Table 11)** (**Methods**). Consistent with defects in differentiation, most variants induced FN1 expression and repressed TBX5 expression (**Figure S3e, S3g**). All frameshift mutations within the targeted exon were classified as hits and exhibited the largest effect sizes among all variant types, reflecting strong loss-of-function effects **(Figure 3c-d, S3g)**. We also identified 42 missense variant hits (15% of all missense edits), including one ClinVar likely pathogenic variant (L135R) and substitutions in two previously identified residues critical for TBX5 and NKX2-5 interaction^41^ (**Figure 3c,3e,3h**). Among variants annotated in ClinVar, VUSs exhibited a higher functional hit rate (22.2%; 6/27) than benign variants (15.8%; 3/19). Beyond identifying documented variants, the vast majority of functional hits (87%) were not cataloged in ClinVar. For example, all 3 single nucleotide substitutions of the reference nucleotide T at chr12 position 114398586 (hg38, codon for TBX5 D166) exhibited large effect sizes, none of which have been observed in human populations. Overall, this prospective analysis identifies variants that functionally impact TBX5, even for variants that have not been observed yet in patient cohorts. (**Figure 3e,h**).

Surprisingly, the functional hits were disproportionately concentrated within two distinct, hotspots of exon 5: Hotspot N-term (chr12:114398671-114398694, 24 bp, AA 131-137) and Hotspot C-term (chr12:114398584-114398594; 11bp, AA 164-166) (**Figure 3e,h, S3f,i)**. Together, these hotspots span 35 bp, corresponding to approximately 12 amino acid residues **(Figure S3h, Methods)**. Notably, these two hotspot regions were depleted of genetic variation in healthy populations (gnomAD), suggesting evolutionary constraint and supporting their functional importance (**Figure 3f, Supplementary Table 12)**. However, AlphaMissense predicts that most variants across exon 5 are pathogenic, highlighting the need for variant function maps to identify critical regions and the need for improved computational models (**Figure 3g, Supplementary Table 13)**^42^. Strikingly, when we map the variant hits to the structure of TBX5 bound to DNA, the two hotspots spatially form a contiguous surface on TBX5 that is distal to the DNA-binding interface (residues T223, K159, and N162 in exon 5 are not in hotspot but are proximal to DNA) (**Figure 3i**). Overall these findings raise the possibility that, despite their location in the annotated DNA binding domain, variants in the TBX5 exon 5 hotspot may not function solely by disrupting DNA binding.

### Newly identified TBX5 variants impact lineage specification programs

As RNA FlowFISH is a unidimensional readout of cell phenotype, we leveraged Variant Perturb-seq to characterize the genome-wide transcriptomic effects of the 77 novel variant hits **(Figure 4a, Supplementary Table 14)**. Demonstrating concordance between the two approaches, variants inducing significant transcriptomic changes in Variant Perturb-seq also showed larger changes in FN1 mRNA levels as measured by RNA FlowFISH **(Figure S4b)**. Notably, strong variants identified by RNA FlowFISH showed significant delay in cardiac lineage commitment **(Figures 4b-c)**.

**Figure 4:**
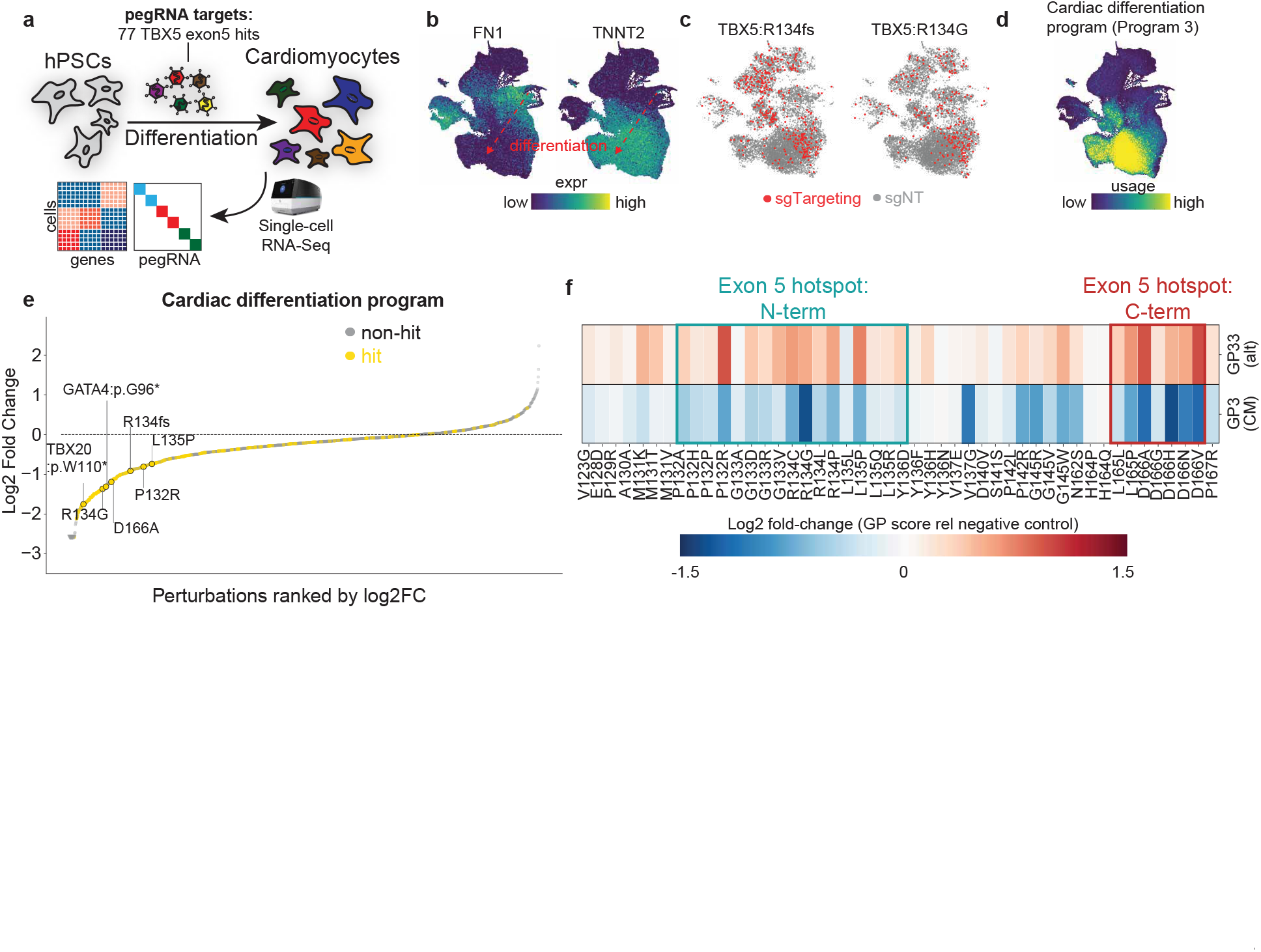
Newly identified TBX5 variants impact lineage specification programs. a) Schematic of Variant Perturb-Seq experiments targeting the 77 variants of TBX5 exon 5 that were hits from the Flow-FISH screen. b) UMAP of FN1 and TNNT2 expression to show axis of cardiac differentiation. c) UMAP of cells with pegRNAs targeting TBX5:p.R134fs and TBX5:p.R134P in red. Control cells with non-targeting pegRNAs shown in grey. d) Cell UMAP illustrating gene program 3 (cardiomyocyte differentiation). e) Waterfall plot of variants ranked by their effect on GP3. f) Heatmap indicating the impact of TBX5 variants on the cardiac differentiation gene program (GP3) and the mesenchymal-like gene program (GP33). Note the strongest scores correspond to variants in the exon 5 hotspots.

To systematically characterize the effects of variants on the transcriptome, we used gene program (GP) analysis^39^ (**Supplementary Table 15)**. We identified GP3 and GP6 as NPPA+ cardiomyocyte differentiation programs potentially under TBX5 regulation by comparing with publicly available TBX5 ChIP-seq data (**Figure 4d, S4a,d-f**). Overall, 31/77 (40.3%) of the novel variants identified by FlowFISH caused significant delays in cardiomyocyte differentiation from Perturb-Seq (**Figure S4c,e**). Similarly, we identified GP33 as an FN1+ mesenchymal gene program (**Figure S4h)**. Consistent with RNA FlowFISH, TBX5 variants causing increased FN1 expression correlated negatively with the cardiac programs GP3/GP6 and positively with mesenchymal program GP33 (**Figure 4e,S4f-i**). Finally, variants in the hotspot regions impacted the cardiac (GP3) and mesenchymal programs (GP33) with among the highest effect sizes (**Figure 4f**). Together, these results functionally confirm that many of the novel TBX5 variants identified have strong impacts on cardiomyocyte cell fate specification.

### Patient variants L135R and H164Q in the TBX5 hotspot are functionally distinct

We selected two patient variants in the TBX5 exon 5 hotspot for deeper functional analysis: L135R and H164Q. Both are ClinVar variants, with L135R classified as a likely pathogenic variant observed as a homozygous mutation in a patient with atrioventricular septal defect^43^. In contrast, H164Q is classified as a VUS and has been observed in two patients with aortic valve disease and “cardiovascular phenotype” (**Figure 5a**). Structurally, L135R is centrally located within a beta-strand of the T-box fold, occurring at an exon 5 mutation hotspot. Conversely, H164Q resides within a structural loop oriented toward the DNA interface (**Figure 3i**). The two variants had distinct functional readouts: from FlowFISH, L135R increased FN1 expression while H164Q reduced its expression **(Figure 3e,h).** In transcriptome-wide analysis, L135R decreased activity of the cardiac gene program, while H164Q was the most significant variant promoting this program (**Figure S5a,b**).

**Figure 5:**
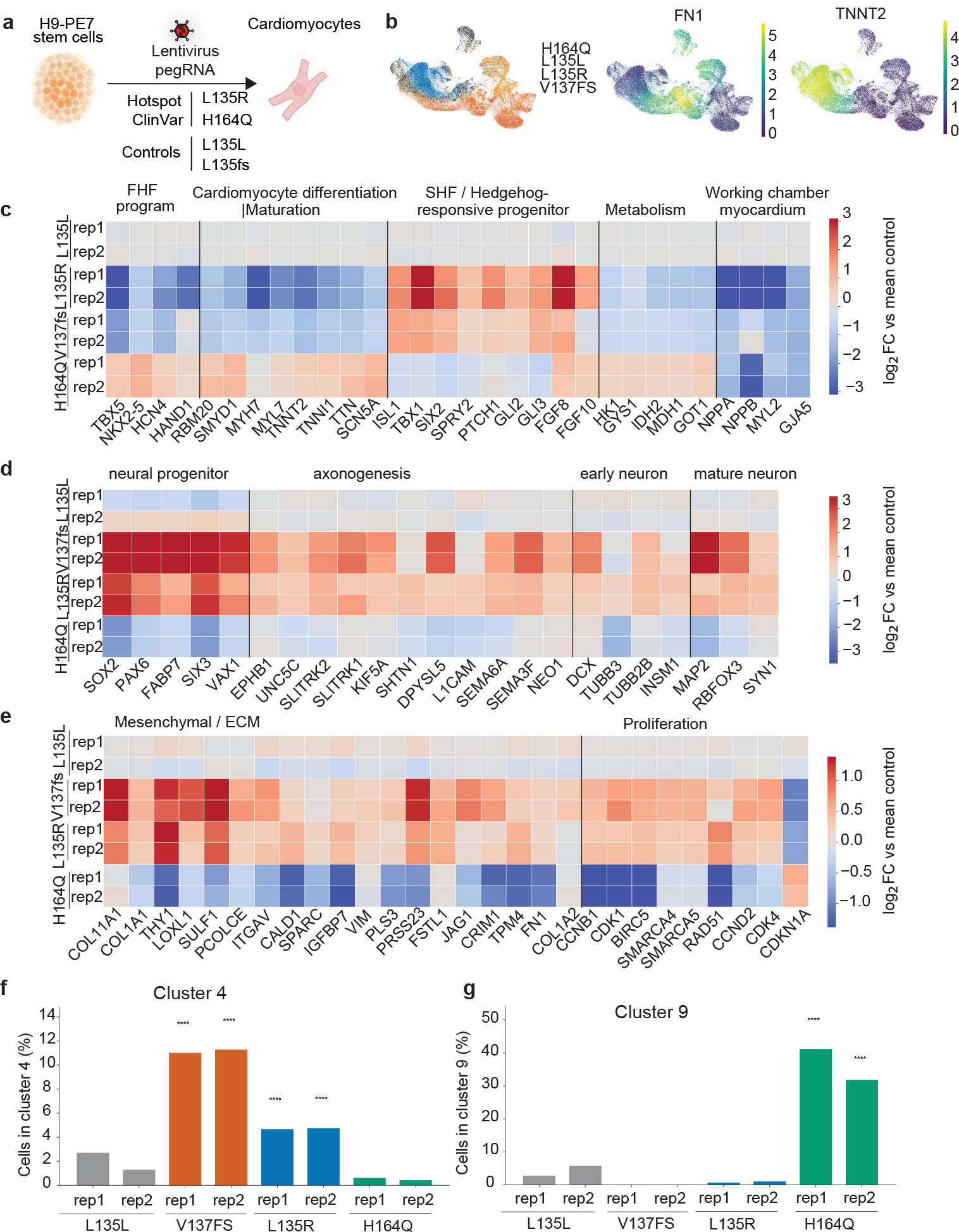
Patient variants L135R and H164Q in the TBX5 hotspot are functionally distinct. a) Strategy to engineer knock-in stem cell models with hotspot variants L135R and H164Q, along with controls L135L and L135fs. b) Single-cell RNA-Seq UMAP illustrating the genotypes of samples and the expression of FN1 and TNNT2. c) Heatmap indicating the expression of markers for: First heart field (FHF), cardiomyocyte differentiation/maturation, SHF/Hedgehog responsive progenitor, metabolism and working chamber myocardium programs. d) Heatmap indicating the expression of markers for: Neural progenitor, axonogenesis, early neuron and mature neuron programs e) Heatmap indicating the expression of markers for: Mesenchymal/ECM and proliferation programs f) Shown is the enrichment of cells in cluster 4 with ECM and collagen fibril organization GO terms represent a mesodermal/mesenchymal signature in cardiac development. g) Shown is the enrichment of cells in cluster 9, representing the mature cardiac differentiation program.

To characterize the cellular functions of L135R and H164Q, we generated variant knock-in stem cells, together with the V137fs frameshift variant as a positive control and the L135L synonymous variant as a negative control **(Figure 5a**, **Supplementary Table 16, Methods**). We then differentiated these stem cells to cardiomyocytes, followed by orthogonal functional testing. Both L135R and H164Q variants retain nuclear localization in a heterologous system **(Figure S5d)**. Examining cardiomyocyte differentiation efficiency, we observed lower TNNT2 mRNA expression in both L135R and V137fs variants compared to the L135L control, while H164Q cells exhibited an increase in TNNT2 expression **(Figure S5c)**.

Consistent with TBX5 loss of function, L135R and V137fs cells exhibited decreased expression of markers associated with first heart field (FHF, the cardiomyocyte lineage), increased expression of extracellular matrix genes like FN1 along with increased proportion of cells in FN1-high cluster, indicative of delayed differentiation efficiency **(Figure 5c,e-f, S5g,i-j)**, and increased expression of genes from alternative lineages representing the second heart field (SHF) and neuronal lineages (**Figure 5c-d**). These results are consistent with the reported role of TBX5 in restricting alternate lineage programs^28,44^, as well as our Variant Perturb-Seq screens **(Figure S2o, S4j)**. In agreement with a role for TBX5 promoting cell cycle exit, L135R and V137fs also elevates expression of proliferation genes (**Figure 5e)**. Strikingly, H164Q cells exhibited the opposite transcriptional phenotypes, with elevated activity of FHF cardiac gene programs and reduced expression of ECM, proliferation, SHF markers and neuronal genes along with increased proportion of cells in TBX5-high cluster **(Figure 5c-e,g, S5h-i).** Importantly, single-cell RNA-Seq analysis of knock-in lines (**Figure 5b**, **S5e-f)** confirms Variant Perturb-Seq results (**Figure S5j)**. However, several chamber-specific myocardial genes, including NPPA, MYL2, and GJA5, were downregulated **(Figure 5c).** These findings indicate that, while H164Q broadly enhances cardiac gene expression programs at the expense of other lineage programs, the effect is not complete. Finally, ATAC-seq showed reduced promoter accessibility in L135R and V137fs at cardiac genes NPPA (44%, 67%) and TNNT2(19%, 46%) while H164Q exhibited increased accessibility at TNNT2 (35%) (**Figure S5k)**, in concordance with gene expression changes **(Figure 5c).** Interestingly, accessibility at the NPPA promoter was unchanged in H164Q despite loss of NPPA expression, suggesting that H164Q may impair transcription through mechanisms beyond altered chromatin accessibility.(**Figure 5c, Figure S5k)**.

Collectively, these findings demonstrate that TBX5 variants within the mutational hotspot have distinct effects on cardiac transcriptional programs, cellular phenotypes, and chromatin accessibility.

### The TBX5 hotspot is a structural surface for co-factor interaction

TBX5 interacts with other transcription factors to coordinate cardiac gene expression and cell fate specification. Consistent with the importance of these interactions, two TBX5 residues previously implicated in NKX2-5 interaction were identified as significant hits in our saturation mutagenesis screen^41^ **(Figure 3e,3i)**. Separately, studies have delineated the important role of TBX5-GATA4 interaction in cardiac cell fate commitment. For example, the GATA4 G296S variant, discovered in a patient with CHD, is thought to partially disrupt the interaction with TBX5 and leads to ectopic activation of alternate lineage programs^28^. However the contribution of TBX5 residues to this interaction remain incompletely understood^19^, in part due to the challenges of experimentally resolving the TBX5-GATA4 protein complex. These observations prompted us to investigate whether the mutational hotspot identified in our screen represents a previously uncharacterized structural interface for the TBX5-GATA4 interaction.

Two pieces of evidence suggest that GATA4 interacts with TBX5 through the exon 5 functional hotspot. First, in our Variant Perturb-Seq screen, we found that GATA4 loss-of-function variants share transcriptional phenotypes that are similar with TBX5 variants in the functional hotspot, particularly at residues 134-135 and 165-166 (**Figure 6a**). Second, through AlphaFold modeling of the TBX5/GATA4 complex, we identified a potential interaction between GATA4 and the L135 hotspot residue on TBX5. The model suggests that a short helical region of GATA4, residues 106-142, binds across a concave surface formed by its modified immunoglobulin-like beta-sandwich fold, with L135 pivotally located at the TBX5/GATA4 interface **(Figure 6b,supplementary Table 18).**

**Figure 6:**
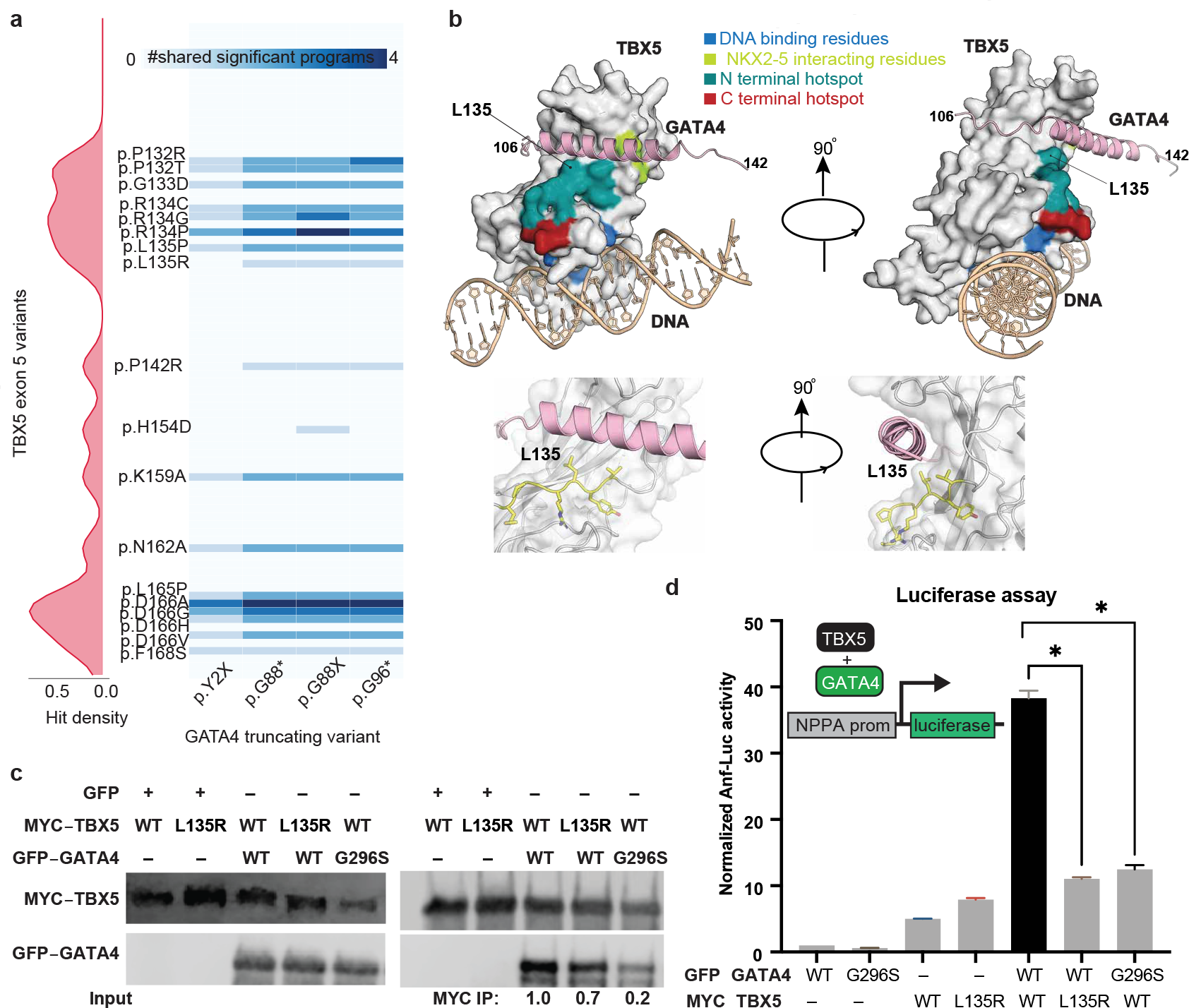
The TBX5 hotspot is a structural surface for co-factor interaction. A) Heatmap summarizing the overlap in significant gene programs between GATA4 truncations and TBX5 hotspot variants. B) Alphafold modeling of the trimeric complex of TBX5 protein with GATA4 (pink) and DNA, showing potential interaction of L135 with GATA4. C) Immunoprecipitation of GFP tagged GATA4 and MYC tagged TBX5 in HEK293 cells showing reduced GATA4-TBX5 interaction with TBX5 L135R. D) Luciferase assay measuring the activity of the NPPA promoter with GFP tagged GATA4 and MYC tagged TBX5, with or without coding variants. TBX5 L135R shows reduced NPPA activity with statistical significance (p<0.05, Unpaired t test with Welch’s correction, 3 replicates -**supplementary Table 17**) indicating disruption of interaction.

We hypothesized that TBX5 residue L135 interacts with GATA4 and that the L135R variant disrupts this interaction. To test this hypothesis, first we performed co-immunoprecipitation with tagged TBX5 and GATA4 full length proteins. Compared with WT TBX5, the L135R variant exhibited ∼30% reduction in co-immunoprecipitation with GATA4, suggesting that this variant may weaken TBX5-GATA4 interaction (**Figure 6c**). To determine whether this reduced interaction affects transcriptional activity, we performed luciferase reporter assays measuring activation of the NPPA promoter, a well-established transcriptional target of TBX5 and GATA4, following exogenous expression of wild type or variant proteins^45^. Co-expression of wild type TBX5 and GATA4 resulted in greater NPPA promoter activity than expression of either transcription factor alone, consistent with their known transcriptional synergy. As a positive control, we used the previously characterized GATA4 G296S variant that is known to disrupt interaction with TBX5 and observed reduced NPPA promoter activation^28^. Importantly, the L135R variant resulted in significant reduction in NPPA promoter activity (p<0.05) (**Figure 6d, Supplementary Table 17**). Together these findings support the notion that TBX5 residue L135 contributes to interactions with GATA4 and that L135R weakens this interaction.

## Discussion

Here, we introduce Variant Perturb-Seq, a high-throughput variant-to-function approach to map genetic variants to transcriptome-wide functional readouts in models of human development. Using Variant Perturb-Seq, we performed a broad screen of transcriptional regulators in cardiomyocytes to identify numerous variants with specific impacts on differentiation. Focusing on TBX5, we used Variant Perturb Seq to establish the potential pathogenicity of individual variants and to classify them by their transcriptional impact. Saturation mutagenesis of TBX5 exon 5 revealed two mutation hotspots (N-term and C-term) that form a contiguous surface distinct from the DNA-binding surface of TBX5. We show that two of these TBX5 variants, L135R and H164Q, have distinct cellular and molecular consequences. Finally, we demonstrate that L135R, which is recessively mutated in a family with CHD, disrupts GATA4 interaction via a novel interaction surface on TBX5.

The identification of human disease mutations often sparks biological discovery^2–4^, and individual variants can function by a variety of mechanisms that directly impact prognosis and treatment^5–7^. Especially given the proliferation of deposited human variants in databases such as ClinVar^18^, Variant Perturb-Seq and other approaches^46^ fill a key methodological gap to link pathogenic variants with specific cellular and molecular phenotypes. Here we demonstrate that Variant Perturb-Seq additionally classifies developmental variants by mechanism of action (MOA). Guided by the high density of patient variants in Exon 5, we performed saturation mutagenesis to confirm a known NXK2-5-interacting surface and to discover a new GATA4-interaction surface on TBX5 (**Figure 3i,6b**). While a prior crystal structure provides solid evidence for the NKX2-5 interaction^41,47^, the GATA4 interaction, discovered by Variant Perturb-Seq and confirmed by orthogonal experiments, was remarkable for two reasons. First, the TBX5-interacting region of GATA4 (AA107-128) is predicted to be unstructured in solution, providing no indication of a potential interaction surface. Second, AlphaFold predicts that GATA4 (AA107-128) adopts alpha helical structure in the presence of TBX5 (**Figure 6b**), thus resembling a small linear motif^48^ (SLiM). SLiMs are intrinsically disordered regions of proteins that adopt structure in the presence of a binding partner^48^, and they are notoriously difficult to computationally predict^49–51^. Thus, through a combination of human genetics and Variant Perturb-Seq, we uncovered a novel protein-protein interaction surface between TBX5 and GATA4.

Aside from revealing an interaction hub, the results of our Variant Perturb-Seq experiments highlight the blindspots in state-of-the-art prediction algorithms. The development of sophisticated models, such as AlphaMissense^42^ and AlphaGenome^52^, has generated much excitement about their ability to predict variant pathogenicity and potential mechanisms of action. For TBX5 Exon 5, AlphaMissense predicted that nearly every amino acid position is sensitive to mutation (**Figure 3g**). Our experimental results potentially contradict these predictions in two ways. First, we observed two discrete mutation hotspots, suggesting that pathogenicity clusters in these residues. Second, multiple amino acid positions encoded by Exon 5 are seemingly robust to mutation. Our results underscore that mutation sensitivity is likely non-uniform across Exon 5, which is not readily captured by AlphaMissense predictions. Taken together, these observations motivate the need for further experimental evaluation of variant function combined with iterative training to improve future predictive models.

## SUPPLEMENTAL FIGURE LEGENDS

**Supplementary Figure 1:**
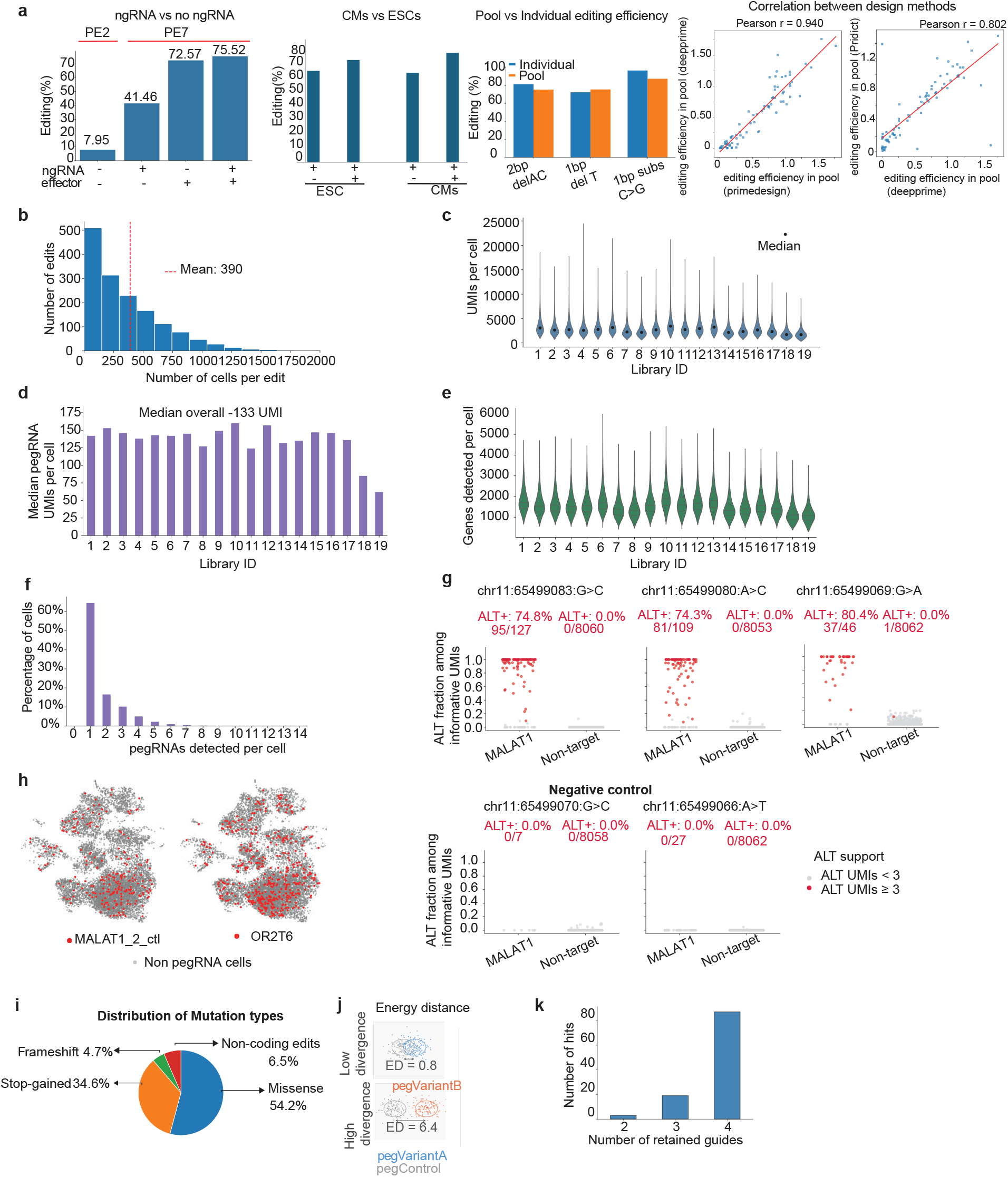
a) Optimization of prime editing conditions. (1) Comparison of prime editing guide RNA (pegRNA) architectures with and without a nicking guide RNA (ngRNA). (2) Comparison of prime editing efficiencies in cardiomyocytes (CMs) and embryonic stem cells (ESCs). (3) Comparison of pooled and individual prime editing approaches for representative edits, demonstrating comparable editing efficiencies. (4) Correlation plot of pool editing efficiency between design methods. b) Number of cells per edit in the Variant Perturb-Seq screen c) Total UMIs per cell in the Variant Perturb-Seq screen. d) Median pegRNA UMIs per cell in the Variant Perturb-Seq screen. e) Genes detected per cell in the Variant Perturb-Seq screen. f) Number of pegRNA per cell in the Variant Perturb-Seq screen. g) Single-cell editing efficiency of the MALAT1 locus across 3 SNVs with intended edit and 2 SNVs as negative control. h) UMAP of cells with negative control pegRNAs for MALAT1 SNV or OR2T6 shown in red and cells with non-targeting pegRNAs shown in grey. i) Distribution of mutation types in the study. j) Schematic illustrating the energy distance analysis and the number of pegRNAs supporting energy distance hits.

**Supplementary Figure 2:**
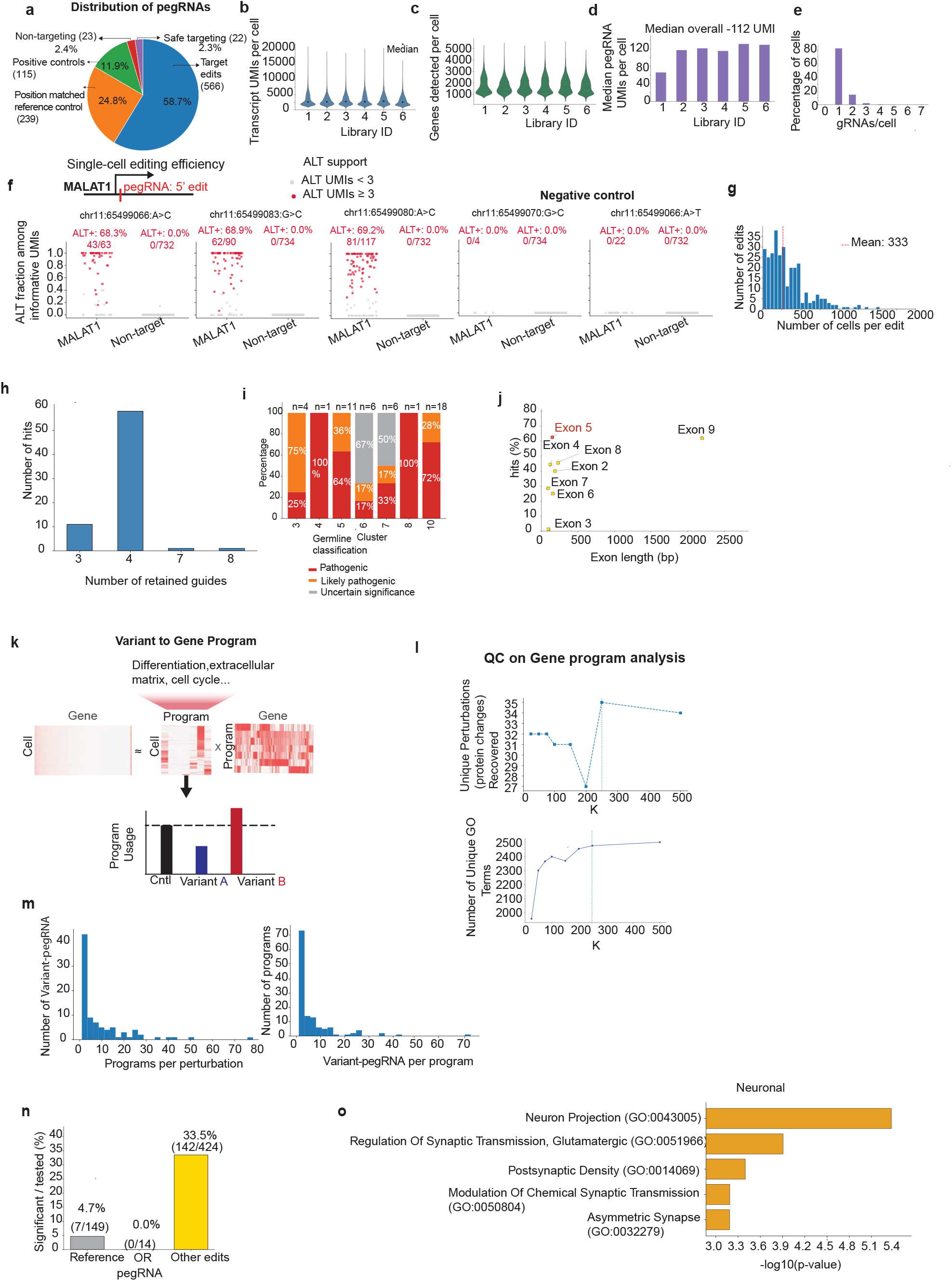
a) Distribution of pegRNAs in TBX5 ClinVar Variant Perturb seq experiment. b) Total UMIs per cell in the Variant Perturb-Seq screen. c) Genes detected per cell in the Variant Perturb-Seq screen. d) Median pegRNA UMIs per cell in the Variant Perturb-Seq screen. e) Number of pegRNA per cell in the Variant Perturb-Seq screen. f) Single-cell editing efficiency of the MALAT1 locus across 3 SNVs with intended edit and 2 SNVs as negative control. g) Number of cells per edit in the Variant Perturb-Seq screen. h) Number of pegRNAs supporting energy distance hits. i) Bargraph of clusters classified by germline classification. j) Distribution of hits by exon size. The graph shows the percentage of hits classified by exon, with exon size (bp) represented on the x-axis and the percentage of hits on the y-axis. Exon 5 exhibited the highest enrichment of hits. k) Schematic of variant-to-gene program analysis. l) Optimization of K for gene program analysis. m) Number of variants per program and number of programs per variant. n) Signal-to-noise analysis of gene program analysis. Edits show a high percentage of hits compared to negative controls (ref and OR edits). o) Gene Ontology analysis for neuronal gene programs.

**Supplementary Figure 3:**
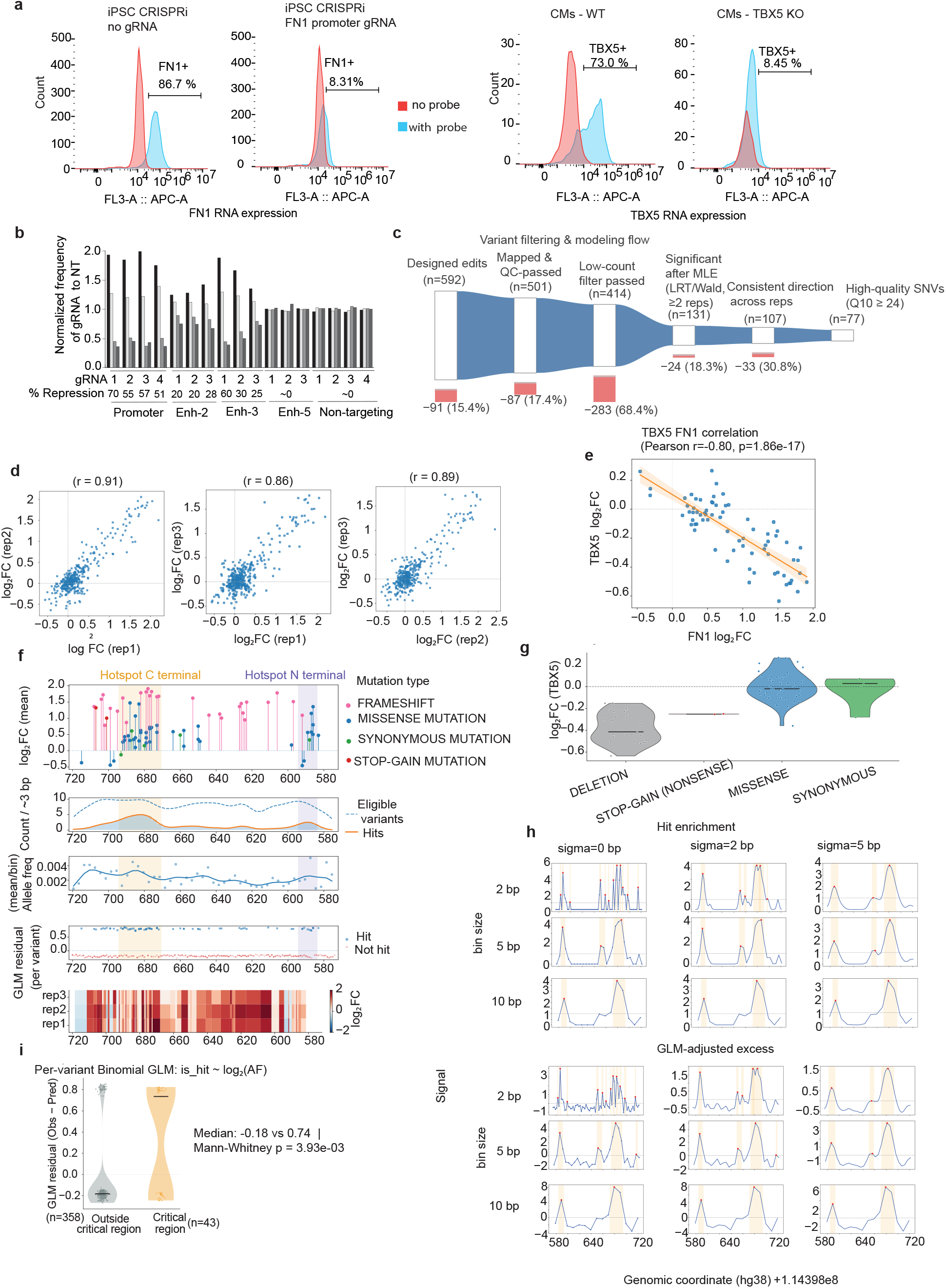
a) FlowFISH probe specificity: 1) Reduction in FN1 expression after CRISPRi targeting of the FN1 promoter demonstrates the specificity of the FN1 probe for FlowFISH. 2) Reduction in TBX5 expression in a TBX5 knock-out line demonstrates the specificity of the TBX5 probe for FlowFISH. b) FlowFISH readouts for TBX5 expression after CRISPRi targeting of regulatory elements. c) Summary of variant filtering and quality control workflow for TBX5 exon 5 saturation mutagenesis screen. d) Pearson Correlation plots between replicates of FlowFISH screens. e) Negative correlation of FlowFISH readouts for TBX5 and FN1 expression. f) Plots for TBX5 exon 5 saturation mutagenesis hits: 1) Lollipop plot across genomic coordinates classified by mutation types. 2) Plot of hits versus background across exon 5. 3) Mean allele frequency (AF) across variant positions from unsorted sample to assess editing efficiency across exon 5. 4) Residuals from a binomial generalized linear model (GLM) predicting hit status as a function of log₂ transformed allele frequency, plotted across genomic coordinates. Residuals represent the difference between observed hit status and predicted hit probability. Blue and red points represent hits and non-hits, respectively. 5) FN1 log2FC heatmap across replicates g) TBX5 expression across mutation types. h) Hit enrichment and GLM adjusted plots for quantitatively determining the hotspot region across bin sizes and sigma.

**Supplementary Figure 4:**
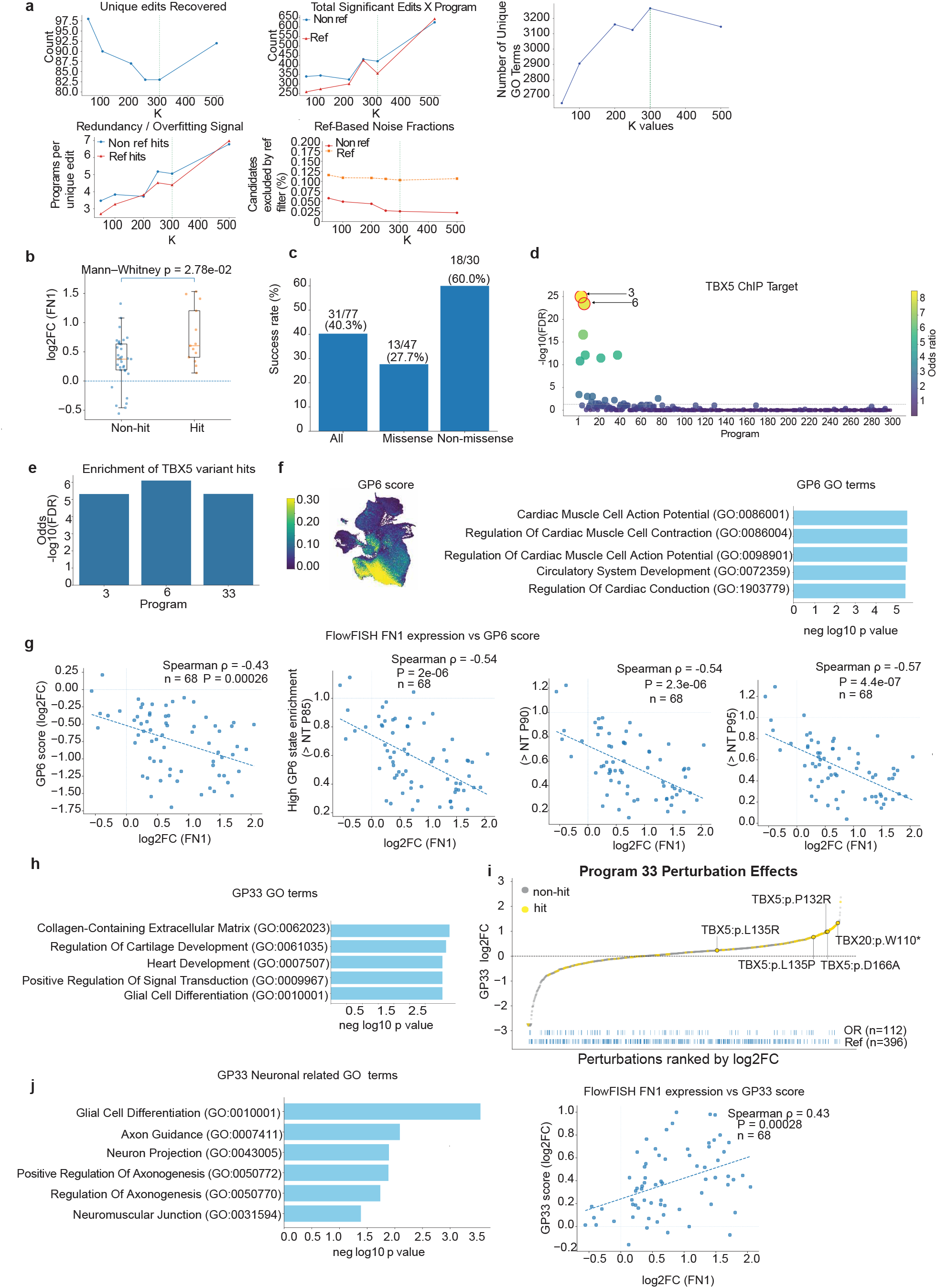
a) Optimization of K for gene program analysis, with unique edits recovered across ref and non ref edits. GO analysis also was used to determine K. At the end, K=300 was selected. **b)** Comparison of FlowFISH-measured effect sizes on FN1 expression between gene program (GP) hits and non-hits identified by Variant Perturb-Seq. GP hits exhibited larger effect sizes on FN1 expression than non-hits with statistical significance (Mann-Whitney test p <0.05) c) Gene program hits classified across mutation types. d) Enrichment of TBX5 ChIP-Seq targets across GPs to identify the GPs most closely associated with direct TBX5 mediated transcriptional regulation. X-axis: GPs; Y-axis: adjusted p-value of Fisher’s exact test. GP3 and GP6 are highlighted as the top programs of enrichment. e) Odds ratios for the enrichment of TBX5 variant hits across GPs. Only GP3, GP6, and GP33 showed significant enrichment (Fisher’s exact test, Bonferroni-adjusted P < 0.05, GP3 -*4.86e-06*, GP 6 -*7.98e-07*, GP33 -*4.79e-06*). f) UMAP of GP6 score and Gene Ontology terms indicating mature cardiac differentiation. g) Correlation plot of FN1 expression from FlowFISH and GP6 score. Showing increased anti-correlation with higher GP6 score. i) all GP6 scores for non targeting cells (NT) ii) NT with greater than 85th percentile GP6 score iii) NT with greater than 90th percentile GP6 score iv) NT with greater than 95th percentile GP6 score h) Gene Ontology enrichment of GP33 with adjusted p-values. i) Waterfall plot of GP33 perturbations indicating enrichment of TBX5 variant hits in the FN1 like program and positive correlation of FlowFISH FN1 expression with GP33. j) Gene Ontology analysis of GP33 to show neuronal related terms.

**Supplementary Figure 5:**
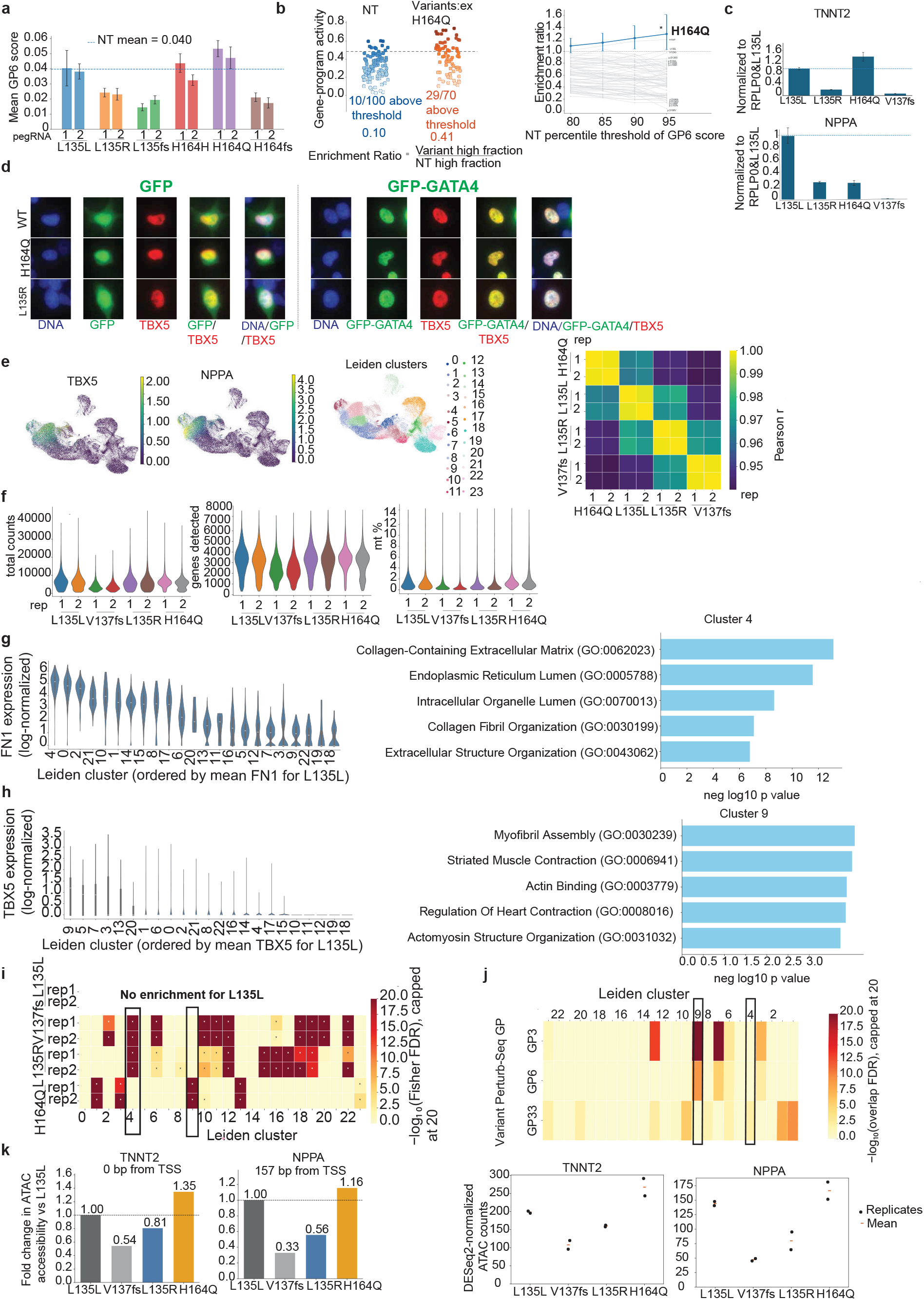
a) Gene Program 6 score for L135L, L135R and L135fs, H164H, H164Q and H164fs w.r.t non targeting from Variant Perturb-Seq of 77 hits. b) (left) Statistical framework to identify variants with higher usage scores in the cardiac differentiation gene program. Each dot represents a cell, with GP scores shown on the y-axis and cells grouped by non-targeting (NT) or variant pegRNAs on the x-axis. GP score thresholds are defined based on the distribution of NT cells. The enrichment ratio is calculated as the number of variant pegRNA containing cells relative to the number of NT pegRNA containing cells within the specified GP score range. (right) Enrichment ratio across different NT thresholds of GP6 score. TBX5 H164Q was the only variant exhibiting significant enrichment (p < 0.05) at any of the tested thresholds, reaching significance at the 85th (P = 0.0247), 90th (P = 0.00959), and 95th (P = 0.0189) percentiles, but not at the 80th percentile (P = 0.0721; one-sided Fisher’s exact test). Error bars indicate 95% confidence intervals, and the dashed horizontal line denotes no enrichment (relative risk = 1). c) qPCR for TNNT2 and NPPA across the genotypes tested, normalized to RPLP0 and L135L. d) Microscopy images of Myc tagged TBX5 variants L135R,H164Q and GFP tagged GATA4 localization in HEK293 cells. e) UMAP of TBX5 (panel 1) and NPPA (panel 2) expression across the genotypes along with Leiden clustering (panel 3). Heatmap of correlation of pseudobulk expression across replicates for the genotypes tested (panel 4). f) Total UMI, total genes detected, and mitochondria percentage of cells after quality control for single-cell RNA-Seq experiment of the genotypes g) (left) FN1 expression across Leiden clusters. (right) GO terms for Cluster 4, which has the highest FN1 expression. h) (left) TBX5 expression across Leiden clusters. (right) GO terms for cluster 9, which has the highest TBX5 expression. i) Enrichment of genotypes across Leiden clusters. Values are colored by -log10 FDR values. P-values are determined by Fisher’s test. Clusters 4 and 9 are highlighted as the clusters with enrichment for L135R, V137Fs, and H164Q respectively. Significance: FDR <0.05, OR>1, both replicates j) Enrichment of top-ranked genes across clusters with gene programs from Variant Perturb-Seq (Figure 4). Clusters 4 and 9 are highlighted as enriched for GP33 and GP3/6 respectively. Values are colored by -log10 FDR values. k) Bulk ATAC-seq analysis across genotypes. Panel 1 shows genotype dependent changes in chromatin accessibility at regions near the transcription start sites (TSSs) of TNNT2 and NPPA. Panel 2 shows normalized ATAC-seq counts across genotypes and replicates, demonstrating concordance between replicates.

**Supplementary Figure 6:**
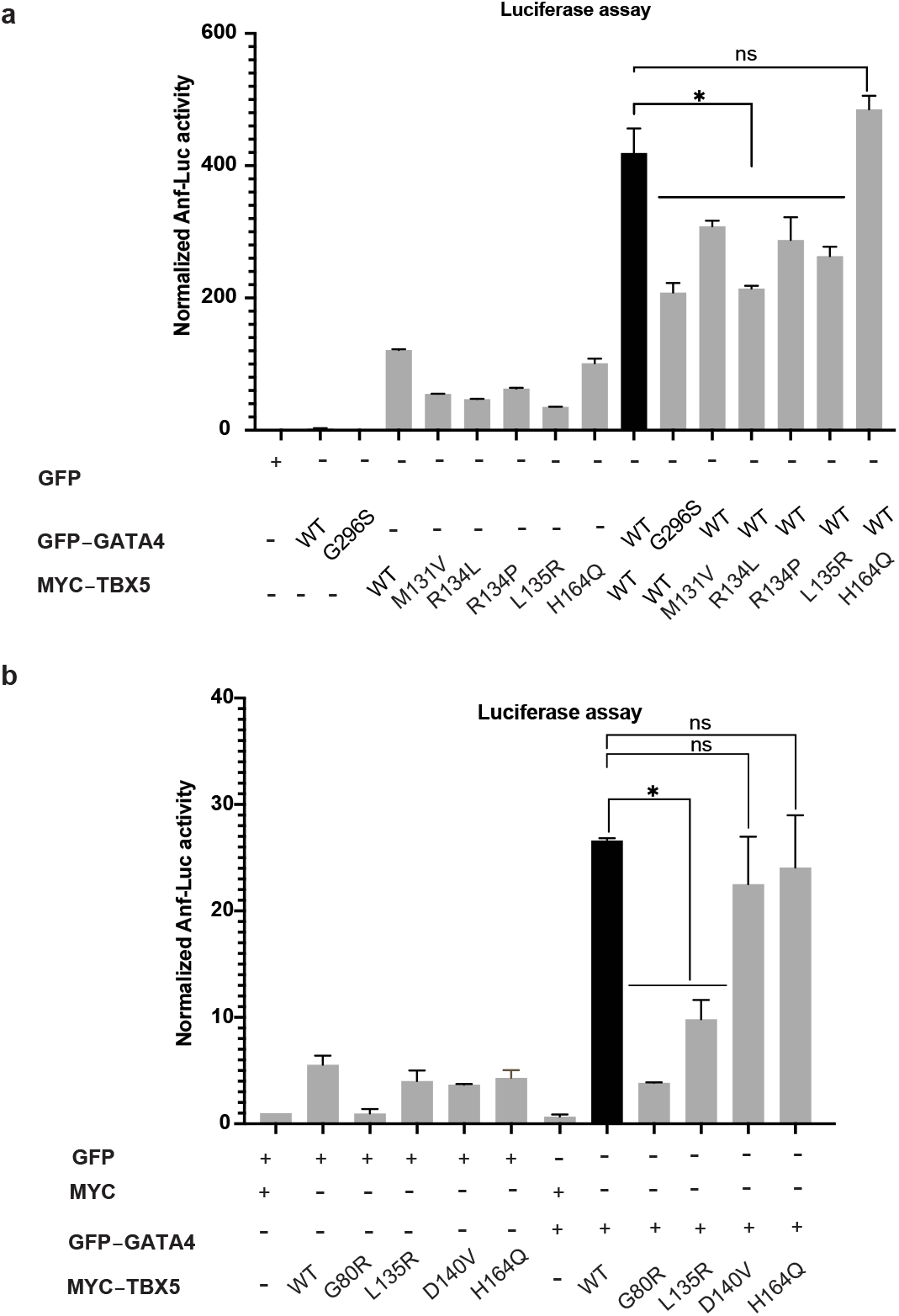
a) Luciferase assays showing no decrease in NPPA promoter activation by H164Q compared to variants in the TBX5 exon 5 N-terminal hotspot (L135R, R134L, R134P and M131V), indicating specificity of GATA4 interactions within the same exon (**supplementary Table 17 -p values)**. b) Luciferase assays show no decrease in NPPA promoter activation by D140V (reported NKX2-5 interacting residue) compared to variants like L135R or other well characterized disease variants like G80R and R237W, indicating specificity of that residue for a particular co factor interaction. (**supplementary Table 17 -p values)**.

## SUPPLEMENTAL TABLE LEGENDS

**Supplementary Table 1:** Primers used in the study

**Supplementary Table 2:** pegRNAs used in optimization

**Supplementary Table 3:** pegRNA list from figure 1 -Variant Perturb-seq screen

**Supplementary Table 4:** Negative control pegRNA list from figure 1 -Variant Perturb-seq screen

**Supplementary Table 5:** Energy distance results from Variant Perturb-seq screen in figure 1

**Supplementary Table 6:** pegRNA list from figure 2 -TBX5 ClinVar Variant Perturb-seq screen

**Supplementary Table 7:** Energy distance results from figure 2 -TBX5 ClinVar Variant Perturb-seq screen in figure 2

**Supplementary Table 8:** GP table from figure 2 TBX5 ClinVar screen

**Supplementary Table 9:** pegRNA list from figure 3 -TBX5 exon5 saturation mutagenesis screen

**Supplementary Table 10:** Raw counts from figure 3 -TBX5 exon5 saturation mutagenesis screen FlowFISH experiment

**Supplementary Table 11:** Hits from figure 3 -TBX5 exon5 saturation mutagenesis screen Flow-FISH experiment

**Supplementary Table 12:** Gnomad TBX5 variant population frequency table

**Supplementary Table 13:** Alphamissense pathogenicity score

**Supplementary Table 14:** pegRNA list for figure 4 -TBX5 77 hits Variant-Perturb seq screen

**Supplementary Table 15:** GP table for figure 4 -TBX5 77 hits Variant-Perturb seq screen

**Supplementary Table 16:** pegRNA for figure 5 -L135L, L135R,H164Q,V137fs lines

**Supplementary Table 17:** p values for figure 6 -Luciferase assay

**Supplementary Table 18:** figure 6 -Structural modeling scores

## Methods

### Experimental Methods

#### Cell culture

Human pluripotent stem cells (WTC11 and H9) are cultured as previously described. In short, H9/WTC11 cells were maintained under feeder-free conditions in mTeSR plus medium (STEMCELL Technologies) and incubated in 37 ⁰C 5% CO2.

#### Cardiac differentiation

WTC11 and H9 are differentiated to cardiomyocytes as previously described^53^. In short, 3 or 4 µM CHIR99021 supplemented CDM3 (RPMI 1640; 0.5 mg/ml human albumin, ScienCell OsrHSA; 211 µg/ml L-ascorbic acid 2-phosphate) for 48 hr followed by 2 µM Wnt-C59 supplemented CDM3 for 48 hr with subsequent media changes every 2 days with CDM3 alone. On day 12 post-differentiation, samples were washed with DPBS and dissociated to single cells with Accutase.

#### Virus packaging

For virus packaging, 8µg of these plasmids were transfected in HEK293T with the 6µg of PMD2.G and 2µg of psPAX2 (Addgene ID: 12259 and 12260). The media was changed the next day and viruses were collected after 48hr of media change.

#### Transduction of virus

Stem cells were infected at 80% confluency using standard protocol to get low MOI or 1 pegRNA per cell (∼30% BFP), followed by BFP-positive sorting for pegRNA/sgRNA integrated cells 2 weeks after infection. These cells proceeded to cardiac differentiation.

#### TBX5 KO line generation

TBX5 KO was created using 2 gRNAs used in a previous study^53^. gRNAs were cloned into plasmids with different fluorescent markers.The plasmids were transfected using Lipofectamine, and cells with the highest dual fluorescence signal were isolated by sorting the top 1% GFP/BFP double-positive population. Single-cell clones were then expanded and validated by PCR. Following PCR validation, the heterozygous and homozygous TBX5 deletion clones were submitted for karyotype analysis at WiCell and were found to have normal diploid karyotypes.

#### Prime editing optimizations

The following optimizations were done to improve prime editing efficiency: (1)prime editing machinery: PE2 vs PE7 ^21^, (2) pegRNA architecture: with and without ngRNA (3) mismatch repair effectors: with and without effectors ^22^ (4) pegRNA design methods ^23,54^ (5) Mutation types :1bp substitution, 1 and 2bp deletions.

##### H9 PE7 line generation

H9 hESCs were electroporated with CLYBL targeting donor plasmids and a PE7 expression plasmid using the NEPA21 system. Following recovery, cells were enriched by FACS for mCherry expression and subjected to puromycin selection. Individual clones were isolated following a second round of FACS. Six of 24 clones were selected based on high and uniform mCherry expression and screened for prime editing activity using paired pegRNAs targeting the HEK3 locus ^55^ **(supplementary Table 2)**. Clone 9 demonstrated consistent mCherry expression and >90% editing efficiency and was selected for subsequent experiments. A stable H9 PE2 line was generated using the same targeting and clonal screening strategy. (2) pegRNA architecture and (3) effectors were tested using TBX5 promoter pegRNA that engineers 3 bp deletion. **(supplementary Table 2)**

#### Plasmid architecture with effector (small binder)

pegRNA cloning with effector: The oligonucleotide pool from Twist was resuspended in low EDTA TE buffer and PCR amplified using pegRNA-Gibson-N2 and pegRNA-Gibson-C2 primers (IDT) with KAPA HotStart ReadyMix (Roche). PCR products were gel purified using the MinElute Gel Extraction Kit (Qiagen) and quantified using Qubit. The lentiviral backbone LentiGuide(hU6)-BFP-hMLH1SB (LW500) was digested with Esp3I (NEB) and gel-purified using QIAquick Spin Columns (Qiagen). The amplified pegRNA library was cloned into the linearized backbone using NEBuilder HiFi DNA Assembly Master Mix (NEB). Assembled DNA was purified using SPRIselect beads (Beckman Coulter) and transformed into Endura Duo electrocompetent *E. coli* (Lucigen). Library coverage was assessed by colony counting and ensured that >1000 colonies per pegRNA. The transformed bacterial library was expanded, and plasmid DNA was extracted using a Zymo Plasmid Midiprep Kit. (4) pegRNA design methods: Tested across 3 tools PrimeDesign^24^, PRIDICT2.0^23^ and DeepPrime^56^ for the same pool of 70 edits in TBX5 locus. (5) Mutation types: 2bp, 1bp deletion and 1bp substitution were designed. pegRNAs were designed using the 3 different designed methods. Lentivirus infection of H9 PE7 was done as described above at low MOI. Cells were sorted for BFP, and the cells were collected for genomic DNA isolation and editing efficiency analysis after sorting. Illumina sequencing was used. To validate the editing efficiency from the pool 3 representative edits from each category: 1bp del-chr12:114398739:delT, 2bp del -chr12:114398625-114398626:delAC and 1 bp substitution -chr12:g.114398634C>G were chosen for individual pegRNA validation

#### Variant Perturb-seq

Each edit was formatted with a 150 bp flanking sequence for compatibility with PRIDICT. PRIDICT outputs were processed using a custom script to select four pegRNAs and two reference pegRNAs per edit. Candidates were prioritized based on their HEK rank, as the presence of the small binder was expected to mimic the mismatch repair (MMR) deficient state of HEK cells. A minimum of two mismatches between pegRNA extension sequences was required to facilitate the downstream process of calling pegRNA for each cell. Spacer and extension uniqueness within each edit group was prioritized, while global spacer overrepresentation was minimized wherever possible without compromising within group uniqueness.

Variant Perturb-Seq on multiple genes were designed based on the gene’s impact on cardiac differentiation from our previous study^25^. To test the breadth of the platform, mutations with potential to cause a spectrum of transcriptomic effects were chosen: Truncating and missense mutations from ClinVar, chromatin regulators, DNA binding mutants of TF, mutations in degraders. Non-targeting controls were chosen from a previously published study.^9^ and random 3bp deletion in olfactory genes were used as safe targeting control. SNVs at 5’ end of highly expressed ncRNA MALAT1 were used as editing efficiency control. TBX5 ClinVar edits were chosen randomly with a split of 70% Variants of Uncertain Significance and 30% Pathogenic/Likely pathogenic variants. Positive controls consisted of edits introducing premature stop codons in transcription factors (TFs) and other genes previously shown to impact cardiac differentiation in our earlier study ^25^.

The H9-PE7 optimized line was used for all Variant Perturb-seq experiments. Library construction, virus packaging, virus transduction were performed as mentioned above. For scRNA-Seq (5’ HT v2), cells were loaded onto a Next GEM Chip N with hash-tag oligo superloading^57^.

#### Flow-FISH Cell line

Dr. Yin Shen’s lab at UCSF kindly provided us with the WTC11-PE2 line for saturation mutagenesis experiments.

#### pegRNA plasmid construction

The pooled prime editing guide RNA library was constructed using a two step cloning process. First, a synthetic oligonucleotide library (Twist Bioscience) was PCR amplified using KAPA HiFi HotStart PCR Master Mix and purified by agarose gel electrophoresis. The amplified library was assembled into an Esp3I digested lentiviral backbone (CROPseq-Guide(MS2)-puro) vector using NEBuilder HiFi DNA Assembly Master Mix (NEB). The assembled DNA was purified using SPRIselect beads (Beckman Coulter) and electroporated into Endura electrocompetent *E. coli* (Lucigen). Following overnight bacterial culture, the intermediate plasmid library was isolated by midiprep. Next, a DNA fragment containing the gRNA scaffold and human U6 (hU6) promoter was PCR-amplified and purified. Both the intermediate plasmid library and the amplified insert were digested with Esp3I, purified, and ligated using Quick Ligase (NEB). The ligated DNA was purified using SPRIselect beads and electroporated into Endura electrocompetent *E. coli*. The final plasmid library was isolated by midiprep following overnight bacterial culture.

#### PrimeFlow Assay

PrimeFlow assays were performed using the PrimeFlow RNA Assay kit (Thermo Fisher Scientific, Cat. No. 88-18005-210) according to the manufacturer’s protocol with modifications to improve cell recovery from cardiomyocytes. Three technical replicates were performed for each experiment. The following PrimeFlow probes were used: FN1 (Alexa Fluor 647, VA1-10134-PF), TNNT2 (Alexa Fluor 750, VA6-3167985-PF), TBX5 (Alexa Fluor 647, VA1-3004690-PF), and RPL13A (Alexa Fluor 488, VA4-13187-PF). FN1 and TBX5 probes were used for fluorescence-based cell sorting, while RPL13A served as an internal control for total mRNA abundance and staining efficiency. TNNT2 expression was used to assess cardiomyocyte differentiation efficiency. Briefly, cells were processed together in a single tube through all steps preceding probe hybridization. At the probe addition step, cells were divided into individual staining conditions, including a no-probe control. For background fluorescence measurements, 100 μL of target probe diluent was added in place of the target probe. Probe hybridization was extended to 3.5 hours to improve signal intensity. Following the final wash specified in the manufacturer’s protocol, five additional washes at 40°C were performed to remove residual unbound probes and reduce background staining.

#### Fluorescence-Activated Cell Sorting

Following PrimeFlow staining, cells were resuspended in PBS supplemented with 0.1% bovine serum albumin (BSA). Cell suspensions were passed through a 40-μm cell strainer immediately prior to sorting. Collection tubes were pre-coated with 0.1% BSA in PBS to minimize cell loss during collection. Sorting was performed using a Beckman Coulter cell sorter. Following sorting, cell pellets were collected by centrifugation at 800 × g for 5 minutes at 4°C, and the resulting cell pellets were immediately frozen for downstream genomic DNA extraction and sequencing analyses.

#### Genomic DNA extraction

Sorted cell pellets were lysed in a lysis buffer containing 50 mM Tris-HCl (pH 8.1), 10 mM EDTA, and 1% SDS. A total of 100 μL of lysis buffer was used per one million cells. Samples were incubated overnight at 65°C to reverse formaldehyde crosslinks and subsequently cooled to 37°C. To remove RNA contamination, 2 μL of RNase cocktail was added to each sample, followed by incubation at 37°C for 30 minutes. Protein digestion was then performed by adding 10 μL of Proteinase K and incubating the samples at 37°C for 2 hours. Following digestion, Proteinase K was heat-inactivated by incubation at 95°C for 20 minutes. 0.7X SPRIselect beads were used for genomic DNA isolation.

#### Prime flow probe sensitivity and specificity

All the probes show at least 2 fold difference between stained and unstained control. FN1: A gRNA targeting the FN1 promoter was designed and cloned into the CRISPRi-dcas9-KRAB backbone^57^.The specificity of the FN1 probe was assessed in the WTC11 CRISPRi line. Cells were infected at low MOI. TBX5: To assess TBX5 probe specificity, we generated homozygous knockout lines deleting the TBX5 region spanning approximately 140 kb. The homozygous knockout showed no detectable TBX5 expression.

#### Prime flow signal to noise assessed using CRISPRi of TBX5 regulatory elements

The WTC11 dCas9-KRAB line from our previous study was used^57^. 43 gRNAs were chosen that targets TBX5 promoter, enhancer 2, 3 and 5 from previous analysis based on target repression levels^53^. Non-targeting gRNAs were included as controls. gRNAs were cloned in the same plasmid architecture from the previous study^57^. Lentivirus infection was used at low MOI to ensure 1 gRNA per cell. Cells were sorted for BFP to enrich cells with gRNA and stained for TBX5 (target) and RPL13A mRNA (control) using Prime Flow probes mentioned above. The cells were processed using the PrimeFlow assay, sorted by FACS and subjected to library preparation as described above. Library preparation was done for gRNA across bins to quantify their abundance. PCR conditions were taken from the previous study^57^. Sequencing of gRNA was done using the Promethion sequencer.

#### TBX5 prime editing screen pilot

A pilot prime editing screen was done to establish FlowFISH assay in cardiomyocytes targeting TBX5. pegRNAs targeting TBX5 promoter, stop codon and splicing sites were designed along with 10 non targeting guides. The pegRNAs were infected in the prime editing cell line using low MOI lentiviral infection. 1:1 representation of targeting and non-targeting pegRNAs were maintained. The cells were sorted by BFP to enrich cells with pegRNA. The stem cells were differentiated to cardiomyocytes and cells were collected on Day 12. Prime flow assay was carried out with FN1 mRNA probe, sorted by FACS, and subjected to library preparation across 4 bins to quantify the abundance of pegRNA. PCR: KAPA HiFi was used with the following conditions. 98C -3’, 27 cycles of 98C -10’’,55C -5’’,68C -2’,10C -inf. 1X SPRI select beads were used for pegRNA purification. Sequencing of pegRNA was done using the Promethion sequencer.

#### TBX5 exon5 saturation mutagenesis

Genomic coordinates corresponding to TBX5 exon5 ( hg38 chr12: 114398573-114398720) were obtained and used to extract the reference DNA sequence from the hg38 genome using BEDTools. For each target sequence, desired edits, including substitutions, and deletions, were computationally generated. Edit annotations were formatted according to the requirements of the pooled prime editing design pipeline (e.g., deletion: A/−; substitution: A/T). Prime editing guide RNAs (pegRNAs) and nicking guide RNAs (ngRNAs) were designed using the PrimeDesign platform described by Pinello Lab^24^ (https://drugthatgene.pinellolab.partners.org/pooled). Unless otherwise specified, default design parameters provided by the platform were used. For each edit, three pegRNA designs were selected. ngRNA spacers generated by the platform were subsequently evaluated using PE3 seed and/or GuideScan2 scores. The highest-scoring ngRNA was selected for each target whenever possible. In cases where multiple suitable ngRNAs were available, additional ngRNAs were included to provide alternative design options.

All selected pegRNA spacers, ngRNA spacers, and pegRNA extension sequences were further screened for the presence of restriction enzyme recognition sites to ensure compatibility with downstream cloning and library construction workflows. Designs containing undesirable restriction sites were excluded or replaced with alternative candidates. Every nucleotide position within the targeted region was systematically mutated to each of the four alternative nucleotides including the reference allele. In addition, single base deletions were designed at every position, generating a library of substitution and deletion variants across the exon. Non-targeting controls consisted of 150 pegRNAs randomly selected from a previously published prime editing library^9^. Safe-targeting controls were designed within olfactory receptor genes, which were selected as putatively neutral genomic regions in cardiomyocytes. Random 3-bp edits were generated within these loci, and 150 edits were selected for inclusion as safe-targeting controls. Lentiviral infection, CM differentiation and FlowFISH was done as described above. Cells were sorted into four expression bins based on FN1 or TBX5 mRNA fluorescence intensity. Approximately 1.2 million cells were collected per bin. Following sorting, cells were processed as described above. Library preparation was done to amplify the TBX5 exon5 genomic region with the following PCR conditions. 95°C for 2’; 27 cycles of 98°C for 20’’, 62°C for 20’’, and 72°C for 25’’; final extension at 72°C for 1’. Illumina sequencing was used to sequence the exon5 genomic region.

### Validation line experiments

#### Generation of L135R and H164Q lines

We generated the lines using H9 PE7 cells and calculated editing efficiency after genotyping using the CRISPRESSO software^58^. We used two independent differentiation wells as technical replicates. We chose polyclonal populations as they reduce founder clone specific effects. Editing efficiencies are provided in the supplementary table (**supplementary Table 16**).

#### scRNA seq with Flexv2

scRNA seq for the L135R, V137fs and H164Q were performed using flex v2 according to the manufacturer’s protocol. (10X Genomics: User Guide CG000834, Rev C)

#### Library preparation for ATAC-seq

The Omni-ATAC libraries were constructed with 50,000 cells for the individual variant lines L135L, L135R, H164Q and V137fs, with two technical replicates from separate cardiac differentiation wells processed for each cell line. In the transposition reaction, cells were incubated with 100 nM of Tn5, 10 mM Tris-HCl, pH 7.6, 5 mM MgCl2, 10% DMF, 0.01% of digitonin, and 0.1% of Tween-20. at 37 °C for 30 min followed by the column cleanup with Qiagen MinElute PCR Purification Kit.KAPA HiFi DNA polymerase (Roche) with 10 cycles of PCR was used for final amplification. 1.2X SPRI beads cleanup was performed after final PCR.

#### Plasmid based assays

To generate mutations in TBX5 and GATA4, Q5 site directed mutagenesis kit from NEB was used according to manufacturers protocol (#E0554S).

#### Luciferase assay

HEk293 cells were transfected with ANF-luciferase, Pcs2 GFP Gata4 (WT or G296S mutant) and pcDNA Myc Tbx5 (WT or TBX5 variants including L135R). 48h after transfection, cells were collected and luciferase assay was done using Bright-Glo reagent from Promega according to manufacturers instructions. Statistical analyses were performed using GraphPad Prism software. Differences between groups were assessed using an unpaired, two-tailed t-test with Welch’s correction. Data are shown as the mean ± standard error of the mean (SEM). A p-value < 0.05 was considered statistically significant.

#### Immunostaining, Immuno-precipitation and western blotting

For immunostaining, differentiated cardiomyocytes were grown on matrigel coated coverslips. Immunostaining was performed as previously described^59^. For immunoprecipitation, pcDNA MYC Tbx5 WT or L135R and pCS2-GFP Gata4 were transfected into Hek293 cells using PEI transfection reagent. 48h after transfection, lysates were collected and Myc co-immunoprecipitation was done according to previously published protocols^60^.

#### RNA extraction, cDNA synthesis and RT-qPCR

RNA extraction was done using Trizol according to previously published protocols. cDNA was synthesized using lunascript RT (NEB) according to manufacturers instructions. qPCR was performed using SYBR-green master mix and specific primers to detect transcript levels. Biorad’s CFX 384 real time qPCR machine was used to quantify transcript levels.

All the primer sequences used in the study are available in the supplementary table. **(supplementary Table 1)**

### Computational Methods

#### Editing efficiency estimation for pooled edits in optimization

Paired-end Illumina sequencing reads were processed using fastp for quality control^61^. The pegRNA extension sequences were used to quantify reads containing the designed edits and corresponding reference sequences. Exact sequence matching was performed using the Aho-Corasick algorithm in both forward and reverse complement orientations of R1 and R2 reads. For substitutions, base quality was assessed at the substitution sites using the 10th percentile of the Phred quality score distribution (Q10). A Phred quality score threshold of 24 was used to exclude low-quality bases at substitution sites. (Editing efficiency is calculated as -(number of reads with edited allele/ Total number of reads)*100 times the number of edits in the pool.

### Variant Perturb-seq

#### scRNA-seq data pre-processing

Raw data were processed according to the manufacturer (10x Genomics, User Guide, CG000513). We developed an inhouse preprocessing pipeline. Briefly, transcriptome was mapped to hg38 with Cell Ranger (version 8.0.1, 10x Genomics). Cells with low unique molecular identifier (UMI) counts or mitochondrial transcript fractions greater than 20% were excluded. Genes with fewer than one count were also removed. HTOs are assigned to cells using FBA^62^. pegRNA mapping was done using peg extension. Fixed length of extension was used by padding it with constant sequence from the backbone. 1 nucleotide mismatch was allowed. pegRNAs are assigned to cells using FBA^62^. Singlet cells (only 1 HTO) with at least 1 pegRNA are used in the following analysis. For visualization, we applied UMAP based on 50 principal components from principal component analysis (PCA).

#### Clonal cell removal

Custom built pipeline was used to remove the effect of clonal cells. Briefly, combinations of pegRNAs were used as a marker. Cells with repeat combinations of the same pegRNA had a high probability of originating from the same founder cell. For these repeat combinations,1 cell per category was kept.

#### Single cell Editing efficiency

Single nucleotide variants were designed in the 5’ end of MALAT1 ncRNA, a highly expressed gene, to serve as an estimate for editing efficiency for Variant Perturb-Seq. cells with either MALAT1 pegRNA or non targeting cells were chosen. BAM files were used to identify the corresponding position, cell ID and UMI ID. Unmapped reads, secondary alignment, reads with mapped quality and base quality less than 20 were discarded. A check was performed using hg38 fasta file to verify ref allele at that position. For a cell to be considered in the analysis, it should pass the read/base quality filters, have at least 1 read covering the position. For every cell and edit, each passing read is classified as: ref, base matches the reference allele; alt, base matches that edit’s alternative allele; and other, base matches neither. Fractions of cells with at least 5 total UMI, 5 reads and min of 3 alt allele UMIs were considered confident edits. The cutoffs were chosen based on median UMIs and reads per cell and per edit location.

#### Energy distance

We adapted the energy distance (E-distance) analysis pipeline previously developed by our laboratory for CRISPRi Perturb-seq to Variant-Perturb-seq to quantify transcriptional similarity between variants based on differences in their gene expression distributions.^25,63–65^. Position-matched reference allele edits and safe-targeting edits in olfactory receptor genes were used as background controls to establish statistical significance and effect-size thresholds. A variant was considered an E-distance hit only when at least two independent pegRNAs showed concordant results.

#### Gene programs analysis

Gene program analysis was performed with consensus non-negative matrix factorization (cNMF) ^39^. cNMF was run for 100 iterations for top 2000 highly variable genes using 0.1 as clustering metric. Significant perturbations were calculated as previously described.^25^. A cutoff P-value of 0.01 was used based on the olfactory receptor genes and reference pegRNAs as negative control. The optimal k was identified based on unique gene ontology, unique edits, unique perturbations x programs recovered at each K and the false positive rate estimated using reference allele and olfactory receptor gene perturbations. For TBX5 driven gene program identification, the following TBX5 ChIP-Seq public dataset was used -https://chip-atlas.dbcls.jp/data/hg38/target/TBX5.10.html. Briefly, peaks around 10kb of TSS and MACS and STRING binding score greater than 100 was used. The data from WT/purified cardiomyocytes was used to be as close to our biological system as possible. Since only D30, D32 data was available these were used. Fisher test was done by intersecting these gene lists and top 300 genes for all 300 gene programs. FDR correction was done using the Benjamini-Hochberg method.

#### Annotation of the gene program

Top 300 genes were used for Gene ontology terms. Cardiac differentiation gene programs and cardiomyocyte cell type are annotated by importance of the marker genes for each gene program based on the previous literature.^25^

#### Cell state fraction

To assess whether TBX5 H164Q altered occupancy of a high gene-program activity state, program usage scores from non-targeting (NT) control cells were used to define thresholds corresponding to the 80th, 85th, 90th, and 95th percentiles of the NT distribution. For each edit, cells carrying any pegRNA corresponding to the same protein change were pooled, and the fraction of cells exceeding each NT-derived threshold was calculated. Enrichment in the high-program state was quantified as the fraction of edit-associated cells above the threshold divided by the corresponding fraction of NT cells above the threshold. 95% confidence intervals for RR were calculated on the log scale. Statistical significance was assessed using a one-sided Fisher’s exact test comparing the numbers of edit-associated and NT cells above and below each threshold.

### FlowFISH

#### CRISPRi FlowFISH

MaGECK was used to map gRNA sequences in the fastq files ^66^. The counts were normalized for sequencing depth before doing downstream analysis (detail method below). For discrete frequency graphs, the sequencing depth normalised values was divided by average non targeting value.

#### Prime editing pilot screen on TBX5 variants with FN1 readout

Custom script was used to map the long pegRNA sequence from nanopore sequencing. Raw FASTQ files were loaded using pysam, and reads were searched in both forward and reverse-complement orientations for the expected pegRNA extension structure using the Python regex package. Extension sequences were extracted from reads containing the flanking constant regions AAGTGGCACCGAGTCGGTGC and CGCGGTTCTATCTAGTTACG, allowing up to two mismatches, insertions, or deletions in each constant region (e ≤ 2) to account for Nanopore sequencing errors. Extracted extension sequences were assigned to reference pegRNA extensions using the RapidFuzz cdist function with the default fuzz.ratio similarity scorer. For each extracted sequence, similarity scores were calculated against all reference extension sequences, and the sequence was assigned to the highest-scoring reference if the similarity score was at least 90 and uniquely exceeded the second-highest score. Ambiguous assignments and low-confidence matches (<90 similarity) were excluded. Read counts were then aggregated for each reference pegRNA extension to estimate abundance. Discrete counts were converted to expression changes using maximum likelihood estimation. (Details below)

#### Variant Quantification and Statistical Analysis

Paired-end Illumina sequencing (148 bp read length) was performed on sorted bins representing distinct expression levels. Raw sequencing reads were processed using Fastp for quality control, adapter trimming, and removal of low-quality reads ^61^. Only reads passing default filtering thresholds were retained for downstream analysis (**supplementary Table 10)**. To quantify variant-level allele frequencies, reads were analyzed using CRISPResso2, which generated base-level allele frequency tables for each sample. A custom reference file containing each designed edit and its 5-10 bp flanking regions was used to map variants to the CRISPResso allele table, enabling precise identification and quantification of edited alleles. Variants with consistently low read counts across all four expression bins were excluded. Specifically, we removed variants falling below the 25th percentile of total counts across all bins to minimize statistical noise from poorly represented alleles. To correct for differences in sorting depth across bins, read counts were normalized by the number of cells sorted per bin prior to statistical modeling. Normalized counts were then used as input for maximum likelihood estimation (MLE), where each variant’s read distribution across bins was modeled as a log-normal probability density function. MLE optimization was performed using the L-BFGS-B algorithm to estimate the mean (μ) and standard deviation (σ) that best fit the observed binned counts^40^. Variants were evaluated for significance using two complementary methods: (1) Wald test, comparing μ_variant to μ_unedited using standard errors derived from the inverse Hessian of the MLE fit. (2) Likelihood ratio test (LRT), comparing unconstrained and μ-fixed models to assess the gain in model fit when μ is allowed to vary. For single-nucleotide variants (SNVs) identified as significant by MLE, base quality scores in raw FASTQ files were validated to assess the reliability of the edit. For each variant position, base quality scores were extracted across all reads covering that site, and the 10th percentile base quality (Q₁₀) was computed. Only variants with Q₁₀ ≥ 24 (Phred+33 scale) were retained, ensuring high-confidence base calls where ≥90% of bases at that position have a base-calling accuracy of approximately 99.6%. Finally, only variants that (i) passed both statistical and quality filters and (ii) showed consistent significance across at least two independent replicates were retained as high-confidence functional variants.

#### Identification of functional-variant hotspots

To identify genomic regions enriched for functional variants within TBX5 exon 5, we quantified functional hit excess after adjusting for allele frequency using a binomial generalized linear model (is_hit ∼ log2(AF)). Adjusted hit excess was aggregated into 10-bp genomic bins and smoothed using a Gaussian kernel (σ = 5 bp). Local maxima were identified using scipy.signal.find_peaks, and hotspot boundaries were defined by the half-prominence widths of the detected peaks, rounded to integer genomic coordinates. We assessed the stability of hotspot locations across bin widths of 2, 5, and 10 bp and Gaussian smoothing parameters of σ = 0, 2, and 5 bp. Two peaks were consistently identified across these parameters, with additional support from enrichment analyses normalized to all eligible variants. The final analysis identified two hotspots: chr12:114398584-114398594 and chr12:114398671-14398694 (hg38). Allele frequency data for TBX5 variants (Ensembl gene ID: ENSG00000089225 were retrieved from the Genome Aggregation Database (gnomAD v4.1.0 GRCh38) on April 9, 2025 ^67^ **(supplementary Table 12).** AlphaMissense pathogenicity scores for TBX5 missense variants(UniProt accession: Q99593) were obtained from the AlphaMissense database using the GRCh38-specific dataset (AF-Q99593-F1-hg38.csv) ^42^ **(supplementary Table 13).**

### scRNA seq pipeline for individual variant lines

#### Quality control

Standard quality control metrics like total UMI counts per cell, number of genes detected per cell, and percentage of counts derived from mitochondrial genes were calculated for each cell using sc.pp.calculate_qc_metrics. Cells with fewer than 200 detected genes were removed to exclude low quality cells and empty droplets, and genes detected in fewer than 3 cells were removed. Cells with greater than 15% mitochondrial reads or with more than 8,000 detected genes ( potential doublets) were excluded from downstream analysis. Following per sample filtering, all samples were concatenated into a single AnnData object for joint downstream processing.

#### Normalization and dimensionality reduction

Samples were normalized for sequencing depth, log normalized using scanpy functions. Highly variable genes (n=2,000) were identified using a batch-aware selection strategy (batch_key=“sample”) to avoid selecting genes driven primarily by sample-specific variation. Principal component analysis was performed on highly variable genes (50 components), followed by construction of a k-nearest-neighbor graph (n_neighbors=15, 30 principal components) and UMAP embedding for visualization. Unsupervised clustering was performed using the Leiden algorithm (resolution=1.0) on the neighbor graph.

#### Pseudobulk correlation analysis

To assess sample level reproducibility and technical consistency, raw UMI counts were aggregated across all cells within each sample to generate pseudobulk expression profiles. Pseudobulk counts were normalized to counts per million (CPM) and log-transformed (log2[CPM + 1]) to enable comparison across samples independent of sequencing depth and cell number. Pairwise Pearson correlation coefficients were calculated between all pseudobulk sample profiles across all detected genes, and results are displayed as a correlation heatmap.

#### Gene expression heatmap-Pseudobulk

Raw gene expression counts were obtained from the counts layer of the single cell AnnData object and aggregated across all cells within each biological sample to generate sample-level pseudobulk counts. Genes were retained if they had at least 10 raw pseudobulk counts in at least two biological replicates from any one experimental condition. Conclusions were insensitive to alternative minimum-count thresholds like 20,30. Sample library sizes were calculated by summing raw counts across all detected genes and cells within each sample. Pseudobulk counts for retained genes were normalized to counts per million (CPM) using total sample library sizes. For each gene, the control baseline was defined as the arithmetic mean CPM of the two L135L control replicates. Expression changes were calculated as log2[(CPM_sample_+1)/(mean CPM_control_+1)], where 1 CPM was added as a pseudocount. Genes were displayed in prespecified biological categories, and samples were shown individually without averaging biological replicates. Heatmaps were generated using Seaborn with a diverging color scale centered at zero. To reduce the influence of extreme values, the symmetric color range was limited to the 95th percentile of the absolute log₂ fold-change values; underlying expression values were not otherwise transformed or scaled for visualization.

#### Cluster gene annotation

Marker genes for each cluster were ranked using the Wilcoxon rank-sum test implemented in Scanpy’s rank_genes_groups function. A cluster-specific cutoff was identified from the elbow of the ranked Wilcoxon-score curve, and genes up to this cutoff were retained. These genes were further filtered to retain markers with a positive Scanpy-estimated log₂ fold change and a Benjamini -Hochberg-adjusted *P* value <0.05. Gene Ontology enrichment analysis was performed separately for each resulting cluster-specific gene list. Significantly enriched terms with an adjusted *P* value <0.05, together with established marker-gene expression, were used to support cluster annotation. Expressed genes in adata.var.names were used as background genes.

#### Cluster cell fraction

For each replicate,the fraction of cells assigned to each leiden cluster was calculated as the number of cells in the genotype in the cluster divided by the total number of cells for that genotype. Statistical significance was calculated using one -sided Fisher’s exact test using control cells across replicates. P values were adjusted by the Benjamini-Hochberg method across all variant-well × cluster tests within each experiment. A well was classified as enriched for a cluster when its adjusted P value was <0.05 and its odds ratio was >1. A cluster was described as reproducibly enriched for a variant only when both variant wells independently met these criteria. Asterisks on variant bars indicate that both wells met the enrichment criteria; the number of asterisks reflects the larger (less significant) adjusted P value of the two wells.

#### ATAC-seq data processing and analysis

Paired-end ATAC-seq reads from human stem cell-derived cardiomyocytes were processed using fastp for adapter trimming and quality filtering^61^. Trimmed reads were aligned to the human reference genome (GRCh38/hg38) using Bowtie2 with the --sensitive preset ^68^. Alignments from individual sequencing lanes were merged using SAMtools^69^. Mitochondrial reads, improperly paired reads, low-quality alignments (MAPQ < 30), and PCR duplicates were removed using SAMtools, followed by exclusion of ENCODE blacklist regions using BEDTools^70^. Chromatin accessibility peaks were called using MACS3 in paired-end mode (BAMPE) with a false discovery rate threshold of q < 0.01.^71^ For visualization, Tn5-adjusted alignments were generated using deepTools, and CPM normalized bigWig tracks were produced at 10 bp resolution^72^. Data quality was evaluated using fragment size distributions, fraction of reads in peaks (FRiP), and transcription start site (TSS) enrichment profiles.

#### Differential chromatin accessibility analysis and visualization

Differential chromatin accessibility was analyzed using PyDESeq2 across four genotypes (L135L, V137fs, L135R, and H164Q), with two separate culture wells per genotype collected at the same differentiation time point (D12)^73^. Raw ATAC-seq counts at consensus peaks were quantified using multiBamSummary from deepTools. Differential accessibility was assessed using L135L as the reference genotype. For gene specific analysis, the nearest consensus ATAC-seq peak within 2 kb of each gene’s transcription start site (TSS) was selected. Raw counts at selected peaks were normalized using DESeq2-estimated size factors and plotted individually for each well. DESeq2-derived log2 fold changes were converted to linear fold changes (2^log2FC), with L135L set to 1, and displayed as bar graphs to visualize relative changes in chromatin accessibility. Given the limited sample size (n = 2 wells per genotype), these analyses were interpreted descriptively to assess genotype associated trends in chromatin accessibility rather than to draw conclusions based on statistical significance.

#### AlphaFold3 modelling of the TBX5-GATA4-DNA ternary complex

To model the trimeric complex consisting of human TBX5 (Q99593), human GATA4 (P43694), and a 44-bp duplex DNA element (-TGGAAATTCTGTGGAAATGTGGAGGGCAGGATAACTTTAAAAGG-) derived from Xenopus nppa promoter, we used the AlphaFold3 server (Abramson et al., 2024) with full length protein sequences. Three independent jobs, using 3 different seeds, produced identical results. Models were ranked by the AlphaFold 3 ranking score, which produced similar TBX5/GATA4 interfaces, and the top-ranked model was carried forward. To validate the models, the AF3 model of TBX5 was structurally aligned with the experimentally determined structures of TBX5 from PDB IDs 5FLV and 2X6V, resulting in 0.33 (159 cɑ atoms) and 0.24 (145 cɑ atoms) Å RMSD, respectively. Predicted interfaces in the ternary model were analyzed with AlphaBridge (Álvarez-Salmoral et al., 2026) and LIVIA (Local Interaction Visualization and Analysis; Kim and Perrimon, 2026). Interface scoring statistics are reported in (**supplementary Table 18)**. Similar results were produced when using truncated sequences for TBX5 (T-box DNA binding domain) and GATA4 residues 100-130.

## Data and code availability

Any additional information required to reanalyze the data reported in this paper is available from the lead contact upon request.

Code used for analyses are deposited at: https://github.com/Hon-lab/Variant-Perturb-seq/

Raw sequencing files and processed data are deposited at GEO accession: GSE356652 (reviewer token: enstsquyfpshjmn).

## Author contributions

Anjana Sundarrajan: Methodology,Software,Validation,Formal analysis,Investigation,Writing– original draft, Writing – review & editing,Visualization

Sushama Sivakumar: Validation, Formal analysis, Investigation, Writing – review & editing,Visualization

Chikara Takeuchi: Methodology, Software

Huan Zhao: Methodology,Validation,Investigation

Minnie Deng: Validation,Investigation

Mpathi Nzima: Methodology,Software,Data curation

David C.Park: Validation

Lei Wang: Methodology, Validation,Investigation

Lydia Flores: Methodology

Sean C. Goetsch: Investigation

Shubham Vashishtha: Methodology

Yihan Wang: Formal analysis

Rongqing Yuan: Formal analysis

Qian Cong: Formal analysis

Benjamin R. Sabari: Methodology

Rhett A. Kovall: Formal analysis, Investigation, Writing – review & editing

Nikhil V. Munshi: Conceptualization, Writing – original draft, Writing – review & editing, Supervision, Project administration, Funding acquisition

Gary C. Hon: Conceptualization, Writing – original draft, Writing – review & editing,Supervision, Project administration, Funding acquisition

## Acknowledgements

We acknowledge the BioHPC computational infrastructure at UT Southwestern for providing HPC and storage resources that have contributed to the research results reported within this paper. This work is supported by NIH (R01HL136604, R01HL151650, R01HL176998, R35GM145235), the Welch Foundation (I-2103-20250403), and the Green Center for Reproductive Biology. We thank Yin Shen (UCSF) for providing prime editing reagents to engineer H9-PE7. We also thank Jesse Engreitz lab (Stanford University) for generously sharing their FlowFISH protocol.

